# Low-frequency spike-phase coupling in the human amygdala and hippocampus tracks stimulus anxiogenicity

**DOI:** 10.64898/2026.12.15.774415

**Authors:** Carlo Cerquetella, Salman E. Qasim

## Abstract

Anxiety-inducing situations unfold dynamically—how does the human brain track this evolution? We analyzed a public dataset of neurosurgical patients who watched an anxiety-inducing video (Alfred Hitchcock’s “Bang! You’re Dead”) while neuronal activity was recorded. We constructed and validated a frame-by-frame anxiogenic index from the video’s audiovisual features. As anxiogenicity increased, power spectra steepened widely, but hippocampal and amygdala neurons did not increase their spiking. Instead, anxiogenicity modulated neuronal spike timing and oscillatory coordination. Right hippocampal neurons locked more strongly to theta and left hippocampal neurons to delta, whereas right amygdala neurons locked less strongly to delta; preferred phases did not change. Pupil diameter and independent suspense ratings did not explain this phase-locking. These patterns disappeared during a second viewing of the identical video, when the outcome was known. Naturalistic anxiogenic context is thus reflected in the timing of single-unit spikes relative to slow oscillations in the hippocampus and amygdala.

## 1. Introduction

Anxiety is a state of heightened awareness elicited by the anticipation of uncertain, negative events^1^. Tracking the continuous evolution of anxiogenic context can be useful. Imagine that as you walk down an unfamiliar street, the lighting gradually deteriorates, the number of people around you dwindles, and you begin hearing footsteps behind you. No single event necessarily signals danger, but the accumulating anxiogenicity of your surroundings is an adaptive signal that allows you to adjust your vigilance and behavior. But these adaptive mechanisms can go awry and lead to excessive, persistent anxiety that diminishes quality of life^2^. Anxiety disorders are among the most prevalent psychiatric disorders and carry a large health and economic burden^3,4^. Unlike fear, a phasic response to an imminent, identified threat, anxiety is sustained and directed at uncertain or distant harm^5,6^. It builds as a situation develops, anticipates an outcome that has not yet occurred, and ends when that outcome is resolved^1^. Identifying its mechanisms and targets for its treatment therefore requires measuring how the brain tracks anxiogenic context from moment to moment.

In rodents, anxiety is studied with experimentally controlled events and contexts^7^, and lesion, pharmacological and electrophysiological studies have mapped the circuits involved^8,9^. Amygdala subregions contribute to acute anxiety responses^10^. Ventral hippocampal activity is an established correlate of anxiety states^11–15^, separable from amygdala contributions^16^, and hippocampal theta is a target of anxiolytic drugs^17^. Ventral hippocampal neurons fire more in more aversive contexts^15^ and increasingly as an expected aversive event approaches^18^. Rodent studies also show that anxiety alters the timing of activity in these circuits as well as its magnitude. Theta synchrony between the ventral hippocampus and medial prefrontal cortex increases in anxiogenic environments^19^, and inhibiting this pathway reduces both the synchrony and anxiety-like behavior^20^. Amygdala and hippocampal theta rhythms synchronize during fear memory retrieval^21^, and basolateral amygdala neurons become entrained to theta when an animal recognizes safety, in both learned fear and innate anxiety^22^. Fear and safety engage competing patterns of theta–gamma coupling in the amygdala^23^, and prefrontal and amygdala neurons phase-lock to a 4 Hz rhythm that precedes and predicts freezing^24^.

In humans, by contrast, most knowledge of the neural basis of anxiety comes from static, non-naturalistic paradigms in which an aversive word, image or cue is presented, withdrawn and repeated, or participants anticipate an unpredictable shock^11,25^. Such designs isolate responses to discrete events of known timing, whereas in everyday life potential danger is assessed continuously as a situation develops^26^. Naturalistic stimuli provide this time course and the ecological validity that controlled designs lack^27–29^. A suspenseful video evokes continuously varying affect while delivering identical input to every viewer, so a single description of the stimulus can be related to neural activity across individuals^30–35^.

Neuroimaging studies have used such stimuli to investigate anxiety. Ratings collected during horror movies tracked activity in the right dorsal amygdala^36^; acute and sustained fear during video viewing engaged dissociable networks^37^; large-scale networks reorganized during anxious anticipation^38,39^, and individual differences in anxiety were related to amygdala connectivity during video viewing^40^. One such stimulus is an edited version of the Alfred Hitchcock television episode “Bang! You’re Dead”, in which a young boy finds a loaded revolver, mistakes it for a toy and carries it through his town, aiming it at the people he meets. The viewer knows that the revolver is loaded while the characters do not. The viewer therefore anticipates harm for 8 min without knowing the outcome, and this danger increases and decreases as the gun moves into and out of view. The episode has been used to study suspense and its neural correlates^32,41^, and in 630 participants from the Cambridge Centre for Ageing and Neuroscience cohort, amygdala–prefrontal coupling during this video tracked suspense in less anxious individuals but was less sensitive to it in more anxious ones^42^. These studies measure the slow hemodynamic signal of large neuronal populations, which reflects aggregate firing rate and high-frequency activity^43^. This signal cannot resolve which neurons carry anxiogenic content or when they fire, and it may not match the time-course of anxiogenic dynamics. Greater spatiotemporal insight into how anxiogenic dynamics and neuronal dynamics co-evolve would inform mechanistic studies of maladaptive anxiety in both animals and humans.

At the level of cells and circuits, the human brain is accessible only through clinical intracranial recordings^44^. One prior study found that amygdala–hippocampal beta coherence tracked self-reported mood over days of clinical monitoring in anxious individuals^45^; this synchrony has since been proposed as a cross-species biomarker of emotional state^46^. Mood variations have also been decoded from activity distributed across intracranial sites^47^. Individual amygdala neurons encoded the emotion that patients perceived in a face more than its physical properties^48^, their firing rates scaled with the intensity of an expressed emotion^49^, and amygdala and hippocampal activity enhanced the encoding of emotional memories^50^. Intracranial recordings have also resolved the timing of these interactions: during fearful-face processing, the amygdala responded before the hippocampus, and amygdala theta and alpha oscillations modulated hippocampal gamma activity^51^. Amygdala–hippocampal interactions in the theta and alpha bands supported, respectively, the discrimination and overgeneralization of similar emotional stimuli^52^. Memory for aversive events depended on the amygdala theta phase to which hippocampal gamma activity and neuronal firing were coupled^53^. Single neurons have also been recorded during video viewing to study how episodes are recalled^54,55^. These studies relied on mood fluctuating over days or on discrete emotional stimuli, and the video studies addressed memory. It is unknown how anxiety that evolves continuously within an unfolding situation is represented. This gap matters because continuous tracking of anxiogenic context defines anxiety, and its poor calibration to the situation is a critical piece of what makes anxiety maladaptive^2^. Its neural basis therefore cannot be inferred from slow mood fluctuations or from responses to static, non-naturalistic stimuli.

Studying anxiety at this resolution requires a continuous measure of how anxiogenic the video is at each moment. Continuous ratings are subjective, and their reliability is limited both across raters and within the same rater^56,57^. Physiological measures such as pupil diameter also respond to factors other than anxiety, including scene brightness^58^. A description computed from the stimulus itself is objective and identical for every viewer. In a video, anxiogenic content is carried jointly by sound and image. Acoustic cues act as intrinsic warning signals: a sound of rising intensity is perceived as approaching and engages the amygdala^59^, and the rough temporal modulation of screams makes a sound more alarming^60^. A soundtrack also changes how the same images are interpreted^61^ and the physiological responses they evoke^62^. Visually, a weapon in view draws fixations^63^ and impairs memory for the rest of the scene^64^. Each cue also occurs at moments that are not anxiogenic, and anxiogenic moments combine different cues; an index that integrates auditory and visual cues can therefore track anxiogenic content where no single cue does.

To address this gap, we analyzed a public dataset of intracranial recordings from 16 patients with epilepsy who watched “Bang! You’re Dead”^65^. Single-unit activity and local field potentials (LFPs) were recorded in the amygdala, hippocampus, anterior cingulate cortex, pre-supplementary motor area and ventromedial prefrontal cortex. We computed a continuous anxiogenic index from the video’s audiovisual features alone and validated it against the patients’ pupil diameter and the suspense ratings of an independent cohort. We then related LFP band power, single-unit firing rate and spike timing relative to the LFP to anxiogenicity. Because 13 patients watched the video twice, every analysis could be repeated with the stimulus unchanged and the outcome known.

Higher anxiogenicity was accompanied by a steeper LFP spectrum across the recorded regions, but not by higher firing rates in the hippocampus or amygdala. Instead, amygdala and hippocampal neurons altered the timing of their spiking in relation to low-frequency rhythms in the LFP. These changes did not emerge as a function of pupil diameter or suspense ratings, or in relation to other regions’ LFPs. On a second viewing, with the outcome known, these spike-field coupling changes were absent or reversed, and the anxiogenicity–pupil relation was significantly reduced. These results suggest that anxiogenic context during naturalistic viewing is carried by the timing of amygdala and hippocampal spiking relative to slow oscillations.

## 2. Materials and Methods

### 2.1. Participants and recordings

This study is a secondary analysis of an existing public dataset acquired, curated and released by Keles et al.^65^ as DANDI:000623 (version 0.240227.2023), from patients implanted for clinical seizure monitoring at Cedars-Sinai Medical Center (Rutishauser and Adolphs laboratories). The dataset is distributed under a Creative Commons Attribution 4.0 International license (CC-BY-4.0), and we reuse it under the terms of that license. Recruitment, surgical implantation, informed consent, ethical approval, stimulus presentation, data acquisition and spike sorting were carried out entirely by those investigators and are described in their paper^65^; we were not involved in these steps and contributed only the analyses reported here. Sixteen patients (sub-CS41, 42, 43, 44, 47, 48, 49, 51, 53, 54, 55, 56, 57, 58, 60 and 62) implanted with depth electrodes for seizure localization watched the edited Hitchcock video “Bang! You’re Dead” once, and 13 of them watched it a second time (sub-CS44, 58 and 60 lacked a second session). Single-unit quality control followed the published criterion, excluding neurons with no spikes during the encoding period; 833 of 835 neurons were retained.

Neuronal spiking and all physiological readouts were aligned to video onset. Both macro and micro local field potentials were stored with a +10 s pad, so we subtracted 10 s to align them; the window from −10 to 0 s served as an LFP-only baseline, retained to reduce edge effects in time-frequency analysis. Both macro and micro LFPs were released at 1000 Hz and band-limited to 0.1–500 Hz^65^. At acquisition the microwires were referenced locally, to a wire within the same bundle^65^. Across the 16 patients the first viewing provided 1514 macro channels (40 to 128 per patient, median 96) and 1224 microwire channels (56 to 80, median 80), over recordings of 705 to 1036 s (median 828 s). We marked 95 microwire channels (0 to 18 per patient) as bad on visual inspection of the raw traces and their spectra (Figure S1). We marked a channel as bad when its trace was flat or carried line noise or artifacts that the other wires of its bundle did not show (62 of the 95 were flat, with a root mean square below 1 µV against a median of 41 µV over the 1129 kept wires, and 12 of the other 33 carried strong 60 Hz line noise). Neurons recorded on these channels were excluded from the spike-field analyses but kept in the firing-rate analysis. Electrode positions were the MNI coordinates listed in the electrodes table of each recording, in which all wires of a microwire bundle shared one coordinate and one anatomical label.

In five of the 29 sessions (sub-CS41 on the first viewing; sub-CS41, 47, 49 and 53 on the second), the released LFP lagged the spikes in discrete steps by up to 5.33 s, because the stored signal repeated preceding blocks of 256 ms (macro) and 16 ms (microwire). We deleted these repeated stretches (43 in the macro LFP, 29.8 s in total, and 41 in the microwire LFP, 3.0 s), after which the microwire LFP lay within 2 ms of the spikes and the macro LFP within 3 ms of the microwire LFP in all five sessions. We measured these lags from the spike waveform that each neuron leaves in the LFP of its own wire and from the cross-correlation of the macro and microwire LFPs. All LFP analyses used the corrected signals. The correction did not change the first-viewing coupling effects, and without it, second-viewing band power tracked anxiogenicity in only 1 instead of 10 of the 40 region-by-band combinations after false discovery rate (FDR) correction.

### 2.2. The anxiogenic index

We built the anxiogenic index to describe how anxiogenic each moment of the video was from the stimulus alone, combining four acoustic cues of danger with three measures of the gun on screen. Audio features were computed with librosa^66^ at 44.1 kHz (n_fft 4096, hop 882). Of the four audio features, looming is the positive smoothed first derivative of the spectral centroid (rising spectral brightness), a spectral analogue of the rising-intensity looming cue^59^. Roughness is the mean spectrogram energy between 30 and 150 Hz, the range of the temporal modulations that make human screams rough^60^. Intensity is |2x − 1| applied to min–max root-mean-square loudness, so that both loud and silent passages read as anxiogenic, and startle is the positive first derivative of loudness. Video features came from a custom-trained gun detector (YOLOv8m) and a person detector (YOLO11m)^67^. A gun detection above a confidence of 0.55 was counted once it had persisted for five consecutive frames, and gaps of up to five frames within a detection were bridged; people were detected above a confidence of 0.6 in frames that contained a gun. We trained the gun detector on 2164 frames of the video labeled by hand (median spacing five frames, 999 with a gun). Three features were derived from the gun detections: gun saliency (bounding-box area as a fraction of the frame), gun-toward-viewer (centrality of a gun that faces the camera) and gun-toward-character (proximity of the gun to the nearest person other than the one holding it).

All features were resampled to the 25 Hz video clock by linear interpolation. Undefined values, such as the orientation of a gun that is not on screen, were set to 0; because features were combined within the visual channel before the two channels were combined, the absence of a gun affected the anxiogenic index only once, through the visual channel. Each feature was scaled to [0, 1] by its 1st and 99th percentiles, with values outside that range clipped. Within each channel, we combined the *n* features by a power mean (the *p*-th root of the mean of the features raised to the power *p*, with *p* = 1.5). This mean lies between the arithmetic mean and the maximum, so a single high feature raises the channel value more than it would raise an arithmetic mean, and it is diluted less by low features. The visual channel then passed through a leaky max-hold: at each 40 ms step, its value was the larger of the current input and the previous output multiplied by exp(−0.04 s / 5 s). The percept of a gun therefore persisted across within-scene cuts and decayed with a 5 s time constant once the gun was gone. The auditory and visual channels were combined by the same power mean, smoothed with a centered 2 s moving average and *z*-scored. No neural, physiological or subjective signal entered the anxiogenic index, which is therefore independent of such signals by construction. The code that builds the anxiogenic index from the feature tables is available with the analysis code (Materials and Methods 2.10). We defined high and low anxiogenicity periods as the upper and lower thirds of this series.

### 2.3. Independent readouts and validation

We compared the anxiogenic index with two independent readouts: the patients’ own putative arousal and attention, measured by eye tracking during video viewing, and continuous suspense ratings from an independent cohort of 22 raters who watched the same video^41^, obtained from that study’s public repository.

The eye-tracking channels of the same recordings provided three signals, each *z*-scored within patient. Pupil diameter, a putative marker of autonomic arousal^68^, was cleaned first, at the native 500 Hz sampling rate. We treated a sample as a blink or artifact when it was missing or non-positive, exceeded three times the patient’s median pupil size, or fell below 60% of the 1 s running median in a run shorter than 0.5 s; the last criterion marked partial lid closures while leaving sustained constrictions intact. Flagged samples were padded by 150 ms on each side and excluded rather than interpolated, so that no values were imputed across long tracking losses; the trace was then *z*-scored over the remaining samples and resampled to the 25 Hz video clock of the anxiogenic index. After cleaning, two patients retained less than half of their samples (sub-CS53, 23%; sub-CS58, 38%), and the validation held without them (pupil *r* = 0.281, 14 of 14 patients positive, Wilcoxon *p* = 1.2 × 10^−4^). Fixation duration assigned each fixation’s duration to every bin it covered. Saccade rate was a binary saccade-occupancy trace smoothed with a Gaussian kernel (sigma = 12 bins = 480 ms). The composite readout was the mean of the three^69^. For each patient, we correlated the anxiogenic index with each eye-tracking readout at 25 Hz (Pearson *r*) and tested these correlations across patients with a Wilcoxon signed-rank test. We used pupil diameter alone, because the composite was driven by pupil diameter and diluted by the other two measures (Table S1); Tables S1 and S2 report all three components wherever the choice could matter.

For each participant, both the anxiogenic index and the readout were averaged into 2 s bins, which reduced redundant within-second autocorrelation; the video yielded 239 complete bins, and the final partial bin was discarded. We estimated their mutual information with a k-nearest-neighbor estimator (k = 3)^70^, which captures dependence of any shape and needs no assumption of linearity. The null distribution came from 500 circular shifts of the readout, which preserve each series’ autocorrelation while breaking the correspondence between the two. Each participant’s mutual information was expressed as zMI, its *z*-score against that null. The group test was a one-sided Wilcoxon signed-rank test on the per-participant zMI, because the hypothesis that information exceeds its null is directional. Tests of whether a measure exceeded its chance level, such as information, phase locking or the fraction of significant neurons, were likewise one-sided; all other tests, including the firing-rate and coupling contrasts, were two-sided, because we specified no direction for them in advance.

To test whether the anxiogenic index predicted the readouts better than its components, we compared its mutual information with each readout with that of each of the seven features and two channels (Materials and Methods 2.2). Mutual information was estimated with a Gaussian-copula estimator^71,72^. Pupil diameter was used at 25 Hz and suspense on the 193 bins of the ratings, with every predictor averaged into the same bins; mutual information was expressed in bits. The estimator subtracts the upward bias expected from a finite sample, which can make an estimate near zero slightly negative; because mutual information cannot be negative, we set such values to zero. The difference was computed per participant (per patient for pupil diameter and per rater for suspense), and a 95% confidence interval for its mean was obtained by bootstrapping participants (2000 resamples). An interval above zero means that the anxiogenic index carries more information about the readout than that predictor. The two gun-orientation features were undefined when no gun was visible or when the gun was too small for the detector to estimate its orientation. In the anxiogenic index, these frames were set to 0, so that an absent or unaimed gun added nothing to it (Materials and Methods 2.2). In the comparison with single features, where each feature was assessed on its own, setting those frames to zero would have introduced artificial values. We therefore computed their mutual information in three additive parts: the information carried by whether a gun is present, by whether we can estimate its orientation when it is present, and by the orientation value where it is defined, with each conditional part weighted by how often its condition held. We also ranked every predictor by its mean information about each readout; the worse of its two ranks was its worst-case rank, whose stability we assessed with a paired bootstrap of participants (2000 resamples). The lag between the anxiogenic index and each readout was the lag of the peak of their cross-correlation, from −15 to +15 s for pupil diameter (25 Hz) and from −8 to +8 rating bins of 2.48 s for suspense, averaged across participants with a bootstrap confidence interval.

Pupil diameter also responds to the brightness of the image. Frame brightness was the mean over each frame of the pixel values converted to linear light (display gamma 2.2), at the 25 Hz frame rate. Using the cleaned 25 Hz pupil trace from the validation, we measured the dependence of pupil diameter on frame brightness per patient as its correlation with frame brightness at the lag at which the first-viewing group correlation was most negative (searched from 0 to 2 s), and as the variance explained by a finite-impulse-response model with frame brightness at 0, 0.2, …, 2 s before each pupil sample. The anxiogenic index–pupil correlation with frame brightness removed was the correlation of the residuals of the two series after regression on that model.

### 2.4. Macro contact selection and band power

We analyzed the LFP from the macro contact closest to each microwire bundle, giving one contact per bundle: 150 in total and 13 to 16 per lateralized region (Table 1). Each contact’s signal was downsampled to 250 Hz and transformed with a Morlet wavelet over 24 log-spaced frequencies from 1 to 30 Hz (wavenumber 6, edge-padded and trimmed). At every timepoint, we regressed log power on log frequency across the 24 frequencies and retained the residual, so that the aperiodic background was removed and what remained was power relative to that timepoint’s own spectral slope^73^ (1/f normalization). Band power was the mean residual over the band’s frequencies. Normalized power and anxiogenicity were averaged into 1 s bins, and for each contact and band we computed a Pearson correlation. The Fisher-*z* transformed correlations entered a linear mixed model per band, either as *z*(*r*) ∼ 0 + C(lateralized region) + (1 | patient) or, for the pooled summary, as *z*(*r*) ∼ 1 + (1 | patient). P values for the 40 lateralized region-by-band combinations were corrected with the Benjamini–Hochberg FDR procedure^74^. Mutual information between normalized band power and anxiogenicity was computed per contact and band with the estimator and circular-shift null of Materials and Methods 2.3 (1000 shifts), on the same 1 s bins. Band power without 1/f normalization, the mean log power over the band’s frequencies, was analyzed with the same models. To test whether the slope of the spectrum changed with anxiogenicity, we correlated the slope of the fitted line, averaged into the same 1 s bins, with anxiogenicity for each contact and tested the patient means with a Wilcoxon signed-rank test. To test whether band power led or lagged changes in anxiogenicity, we correlated the two at lags from −10 to +10 s, with significance from a circular-shift null of the maximum over lags and FDR correction across regions.

**Table 1.** Recording inventory by lateralized region. Neurons are the putative neurons passing quality control that enter the firing-rate analysis; macro contacts are the in-region contacts (one per microwire bundle) entering the band-power analysis; neurons (coupling) are those with a usable in-region macro phase reference. Fewer neurons enter each coupling test (Table 2; Table S11), because a neuron is excluded from a band when it has fewer than 50 spikes in either condition (Materials and Methods 2.6).

| **Region** | **Patients** | **Neurons** | **Macro contacts** | **Patients (coupling)** | **Neurons (coupling)** |
|---|---|---|---|---|---|
| L-Amy | 12 | 126 | 15 | 12 | 109 |
| R-Amy | 13 | 138 | 16 | 13 | 115 |
| L-Hip | 8 | 66 | 15 | 8 | 60 |
| R-Hip | 11 | 90 | 16 | 10 | 82 |
| L-ACC | 8 | 62 | 14 | 8 | 60 |
| R-ACC | 12 | 77 | 16 | 12 | 70 |
| L-preSMA | 11 | 97 | 15 | 11 | 93 |
| R-preSMA | 12 | 85 | 16 | 12 | 79 |
| L-vmPFC | 8 | 35 | 13 | 8 | 34 |
| R-vmPFC | 10 | 57 | 14 | 10 | 54 |
| Total | 16 | 833 | 150 | 16 | 756 |

### 2.5. Single-unit firing rate

Spikes were counted in 1 s bins, and the resulting firing rate was *z*-scored within each neuron. The anxiogenic index was averaged into the same bins. For each neuron, we computed the Pearson correlation between spike count and anxiogenicity, with significance from 1000 circular shifts. We then tested these correlations in each region in two ways. Across patients, we averaged the correlations over each patient’s neurons and compared the patient averages with zero (one-sample Wilcoxon signed-rank test; patients with at least three neurons in the region; FDR correction across the 10 lateralized regions). Across neurons, we used the same sign-flip permutation test as for coupling (Materials and Methods 2.6), and a binomial test compared the fraction of significant neurons with the 5% expected by chance, or with 2.5% for each direction. A linear mixed model, with intercepts for patients and for neurons within patients, gave the direction of the relation in each region. We report it for direction only, because it treats consecutive time bins as independent. Mutual information between each neuron’s rate and anxiogenicity, and between rate and each of the seven features, was computed with the estimator and circular-shift null of Materials and Methods 2.3 (1000 shifts), tested per region across neurons and across patients, with FDR correction across regions and features.

To test whether neuronal spiking led or lagged changes in anxiogenicity, we correlated each neuron’s rate with anxiogenicity and with its rate of change at lags from −10 to +10 s, against a circular-shift null of the maximum over lags; a neuron’s peak lag was classified as before (−2 s or earlier), during (−1 to +1 s) or after (+2 s or later) anxiogenicity. In the three patients whose two viewings were recorded on the same day and spike-sorted together (sub-CS41, 43 and 62), a neuron was tracked across viewings when it retained its identity and channel.

### 2.6. Spike-field coupling

We computed phase-locking for each neuron relative to the nearest macro contact rather than to a microwire, because the macro contact has a larger surface area and lower impedance and is less affected by spike bleed-through, which would inflate coupling on the local wire. We also preferred the macro contacts for every field analysis because the microwires favor single-unit isolation at a high signal-to-noise ratio, not recording of the local field, and because their local reference, a wire of the same bundle, largely cancels the oscillations shared by the wires of the bundle. Phase was obtained by a third-order zero-phase Butterworth band-pass filter and the Hilbert transform in delta (1–4 Hz), theta (4–8 Hz), alpha (8–12 Hz) and beta (12–30 Hz). Coupling was quantified as the pairwise phase consistency (PPC)^75^, *z*-scored against 1000 circular shifts of the spike train (zPPC), and computed separately within the high and low thirds of the series that defined the two conditions; neurons with fewer than 50 spikes in a condition were excluded. To parameterize the oscillations, we used eBOSC^76^, which describes them relative to the aperiodic (1/f) background of the power spectrum at each contact. It identifies the episodes in which band power stays above a quantile of this background for at least three cycles (wavenumber 6, 24 frequencies from 1 to 30 Hz, 250 Hz). We set the quantile low (0.15), so that the episodes depended little on the power level, which itself varied with anxiogenicity. Coupling was computed from the spikes in these episodes. The group test was a sign-flip permutation test across neurons (1000 permutations) on the high-minus-low difference; the conservative test was a Wilcoxon signed-rank test across patients on their mean neuron difference, restricted to patients with at least three neurons. Our hypotheses concerned the amygdala and hippocampus in the delta and theta bands, the structures and rhythms implicated in anxiety in rodents^17,19,22,24^; FDR correction was therefore applied over these 8 lateralized combinations, and over all 40 for comparison. We recomputed each effect leaving out one patient at a time and compared the anxiogenicity split with the other splits by applying the sign-flip test to the per-neuron difference of their high-minus-low values.

In every analysis, high and low periods were the upper and lower thirds of the defining series: the anxiogenic index or, in the specificity analyses, the patient-averaged pupil diameter or the mean suspense rating. Coupling was analyzed with the hemispheres kept separate throughout. Band power is reported both lateralized and pooled across hemispheres (Tables S3 and S4). The effect of pooling on the coupling analysis is given in Table S5.

To test whether a coupling change was specific to the in-region macro field, we also paired each of the 716 neurons with at least 50 spikes in each condition and a usable phase reference with the in-region macro contact of every other localized region of the same patient. For each neuron, the change on its own field was compared with the mean change over the fields of the patient’s other regions (local minus remote), with the same permutation and patient-level tests.

### 2.7. Preferred phase and phase reset

For each of the three coupling effects, the phase of the same in-region macro contact, filtered in the same band, was taken at the same spikes (0° at the field peak, ±180° at the trough, +90° on the falling edge, −90° on the rising edge). A neuron’s preferred phase was the circular mean of its spike phases and its locking strength the resultant length, with individual significance from a per-neuron circular-shift null; the concentration of preferred phases across neurons was tested with the Rayleigh test^77^, on the individually locked neurons where enough were locked and otherwise on all neurons. Because macro-contact polarity may differ across contacts or patients, we compared high- and low-anxiogenicity periods within each neuron by the shift in preferred phase.

To test whether increases in anxiogenicity reset the phase of the local rhythms, we measured the consistency of delta and theta phase across these increases, on the same in-region macro contacts (15 or 16 per region) and with the same filters. Because the 2 s moving average blurs the moment of an increase, we located the increases on the anxiogenic index before this smoothing (Materials and Methods 2.2) and took the 60 steepest, at least 2 s apart. At each time around the increases, we computed the PPC of the phases across events and averaged it over contacts. We tested the highest value within 1 s after the event against the same maximum for every circular shift of the event times, with FDR correction across the 8 hypothesized combinations. We repeated the test with the 30 steepest increases, with increases of the smoothed index (peaks of its rate of change above 1.0, 1.5 and 2.0 SD) and, as a positive control, with the 84 hard scene cuts annotated in the code released with the dataset^65^. Simulations showed that the test detected a delta reset reliably, but a theta reset only when its timing was precise (SD ≤ 25 ms).

### 2.8. Amygdala-hippocampus interaction

The interaction between the amygdala and the hippocampus was measured between their macro contacts, ipsilateral (31 pairs in 16 patients) and contralateral (30 pairs in 15 patients). Coherence of the complex wavelet coefficients was computed in 1 s epochs per band, compared over the video with a shifted-signal null, and compared between high- and low-anxiogenicity epochs against a null in which anxiogenicity was circularly shifted, with FDR correction across the four bands. To test whether neurons of the two structures fired together more in high-anxiogenicity periods, we followed Girardeau et al.^78^ for pairs of amygdala and hippocampal neurons with a rate of at least 0.5 Hz (1023 ipsilateral and 1135 contralateral pairs). Coactivation was the correlation of the two neurons’ spike counts in 50 ms bins, which measures whether they became active in the same short windows; we also computed it after removing the mean of each 1 s epoch, so that slower rate changes shared by both neurons did not contribute. Synchrony was the excess of spike pairs within 25 ms of each other over the number expected when each hippocampal spike was moved at random within its 100 ms interval, which measures precise spike timing beyond any shared change in rate. Spikes that coincided within 1 ms across the two structures, which reflect a shared electrical artifact, were removed first. This step removed a median of 0.45% of a neuron’s spikes per pair, about the chance level (0.35%), and up to 37.5% in sub-CS48, where the artifact was more concentrated. For each measure, the high-minus-low difference was averaged over each patient’s pairs and tested against 1000 circular shifts of the anxiogenicity labels, with FDR correction over the three measures, separately for ipsilateral and contralateral pairs.

### 2.9. Second viewing and eye movements

We repeated every analysis on the second viewing with the same code in the 13 patients who watched the video twice, on the same day (3 patients) or one to three days apart (10 patients). Because the anxiogenic index was computed from the video, it was identical on both viewings, so differences between viewings cannot arise from the stimulus. Comparison with the first viewing was also restricted to the same 13 patients, so that the viewings were compared within subjects. Patient-level measures were compared with Wilcoxon signed-rank tests, and band power with paired contact-level models. Neurons, which were spike-sorted separately for each viewing except in sub-CS41, 43 and 62, were compared with mixed models with a patient random intercept, supplemented by a Wilcoxon signed-rank test on paired patient means; fractions of significant neurons were compared with Fisher’s exact test.

Gaze was recorded at 500 Hz in screen pixels, averaged into 10 ms bins, and centered and scaled per session because the video did not fill the screen. We defined gaze reinstatement as how much closer second-viewing gaze was to the patient’s own first-viewing gaze than to the other patients’ first-viewing gaze at the same video moment, and compared it with the same difference computed with the first viewing shifted by several minutes. The cross-correlation of second-viewing with first-viewing gaze (horizontal and vertical averaged after Fisher transformation) was computed for lags of up to 5 s.

### 2.10. Software and reproducibility

Analyses were run in Python with numpy^79^ 1.26, scipy^80^ 1.16, pandas^81^ 2.3, statsmodels^82^ 0.14, matplotlib^83^ 3.10, pynwb^84^ 2.5, mne^85^ 1.10, eBOSC^76^ 0.10dev, nilearn 0.12, OpenCV 4.9 and scikit-learn 1.7. Every figure and every table in this manuscript was generated directly from the analysis outputs. Analysis code is available at https://github.com/CarloCerquetella/ProjectHitchcock (repository will be public upon publication).

## 3. Results

### 3.1. A multimodal anxiogenic index tracks the narrative and is validated by pupil diameter and independent suspense ratings

Unlike classical psychophysical tasks with discrete stimuli, the video used here, an 8 min edited version of Alfred Hitchcock’s “Bang! You’re Dead” (Materials and Methods 2.1), was designed to elicit continuously varying, naturalistic anxiety. In the episode, a child carries a loaded revolver through his town, believing it to be a toy, so the danger rises each time the gun appears and points at someone. The same episode has served as an anxiogenic stimulus in studies of suspense^32,41^ and of how anxiety shapes amygdala–prefrontal responses^42^.

Anxiety during a narrative is not tied to a single cue: comparable anxiety can arise from a gun aimed at the viewer in a silent scene or from a loud, rough soundtrack with the gun out of frame. We therefore derived the video’s moment-to-moment anxiogenicity from both channels (Figure 1A; Materials and Methods 2.2). Four acoustic features (looming, roughness, intensity and startle) and three visual features (the gun’s size and its orientation toward the viewer and toward a character) were combined into an anxiogenic index that follows whichever cue is high at each moment (Figure S2).

**Figure 1.**
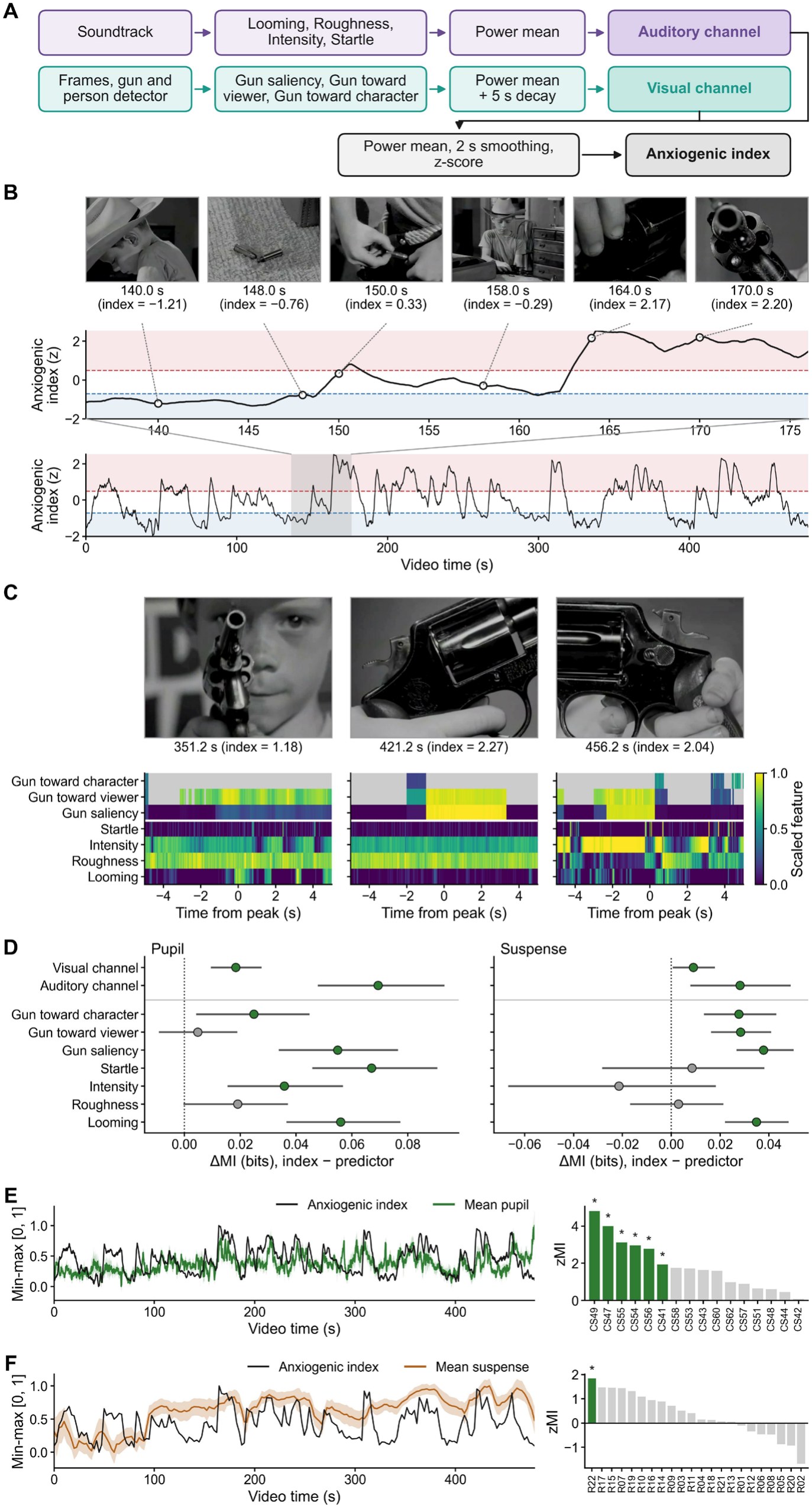
The anxiogenic index: construction, correspondence with the video, comparison with its components and validation. (A) The anxiogenic index is built from the video alone. An auditory channel is computed on the soundtrack from looming, roughness, intensity and startle; a visual channel is computed from a trained gun and person detector, from gun saliency and the gun’s orientation toward the viewer and toward a character, and decays with a 5 s time constant once the gun is gone, so that the percept survives within-scene cuts. Every feature is scaled to [0, 1], the features within a channel are combined by a power mean, and the two channels are combined the same way before 2 s smoothing and *z*-scoring. (B) Example of one escalating sequence in the video: frames at six times with the anxiogenic index at each (top), the anxiogenic index from 136 to 176 s (middle) and its position in the whole video (bottom, gray band). Dashed lines and shading mark the upper and lower thirds that define the high and low anxiogenicity conditions throughout. (C) Three moments of high anxiogenicity with different feature mixtures: the frame at the peak and the seven features, each scaled to [0, 1], from 5 s before to 5 s after it; gray marks gun orientations that are undefined. (D) Difference in Gaussian-copula mutual information about pupil diameter (left; 16 patients) and suspense (right; 22 raters) between the anxiogenic index and each feature or channel; mean across participants with bootstrap 95% confidence interval, green where the interval excludes zero. (E) The anxiogenic index and the mean pupil across the 16 patients, with its 95% confidence interval shaded, both scaled to [0, 1] (left), and the per-patient mutual information between the anxiogenic index and pupil diameter, *z*-scored against the circular-shift null (zMI) and sorted (right); green bars with an asterisk are individually significant at *p* < 0.05. Blinks, partial eyelid closures and tracker artifacts are excluded. (F) The same for the mean suspense rating across the 22 raters and the per-rater zMI.

Anxiogenicity tracked the narrative (Figure 1B). In one escalating sequence, it stayed in the lower third while no gun was in view (−1.21 at 140 s; −0.76 at 148 s) and increased as the revolver came into view and a cartridge was loaded (0.33 at 150 s). It fell when the gun was small in the frame (−0.29 at 158 s) and reached the upper third when the cylinder filled the frame and the muzzle turned toward the viewer (2.17 at 164 s; 2.20 at 170 s). High-anxiogenicity moments combined different features (Figure 1C; Figure S2B). At 351.2 s, the gun was turned toward the viewer while roughness was high; at 421.2 s, the gun filled the frame; and at 456.2 s, the soundtrack was loud and the gun was in view for only part of the window.

To confirm the utility of combining the seven features, we compared how much information the anxiogenic index and each feature carried about two independent readouts: the patients’ pupil diameter and the suspense ratings of an independent cohort (Materials and Methods 2.3). The anxiogenic index carried more information than 5 of the 7 features about pupil diameter and than 4 of the 7 about suspense; no feature carried significantly more information than the anxiogenic index about either readout (Figure 1D; Table S6). It also carried more information than either channel, both about pupil diameter (auditory, difference 0.069 bits, 95% CI 0.048 to 0.093; visual, 0.018 bits, 0.010 to 0.028) and about suspense (auditory, 0.028 bits, 0.008 to 0.049; visual, 0.009 bits, 0.001 to 0.018). Features most informative about one readout ranked low for the other: gun-toward-viewer ranked second of the 10 predictors for pupil diameter but eighth for suspense, and intensity first for suspense but sixth for pupil diameter. The anxiogenic index ranked first and second, respectively, and had the best worst-case rank across readouts in 89% of participant bootstrap resamples.

We next validated the anxiogenic index against continuous suspense ratings from a separate cohort of 22 raters and the patients’ own pupil diameter, an eye-tracking measure of putative arousal and attention (Figure 1E, F; Materials and Methods 2.3). Mutual information with anxiogenicity exceeded the circular-shift null at the group level for both readouts (Table S7; example nulls in Figure S3). For pupil diameter, it was above the null mean in all 16 patients and individually significant in 6 (Table S8; binomial *p* = 8.1 × 10^−5^; mean zMI = 1.87, group Wilcoxon *p* = 1.5 × 10^−5^). For suspense, it was above the null mean in 15 of 22 raters and individually significant in 1 (Table S9; mean zMI = 0.34, group Wilcoxon *p* = 0.043).

Of the eye-tracking measures, pupil diameter carried this dependence^69^. Its mutual information with anxiogenicity exceeded that of the three-measure composite that includes it (mean zMI 1.87 vs. 0.67), and the composite was individually significant in 2 of 16 patients (binomial *p* = 0.19). Patient-level correlations showed the same ordering: pupil *r* = 0.274 (16 of 16 patients positive, Wilcoxon *p* = 3.1 × 10^−5^) vs. composite *r* = 0.079 (*p* = 0.0052); fixation duration correlated with the opposite sign (*r* = −0.050, *p* = 0.013), and saccade rate was not significant (Table S1; Figure S4A). We therefore used pupil diameter as the eye-tracking readout throughout. At peak correlation, pupil diameter lagged anxiogenicity by 0.28 s (95% CI −0.88 to 0.40 s) and suspense ratings lagged it by one 2.48 s rating bin (95% CI 0 to 4.96 s; Figure S4B, C).

Because pupil diameter also responds to light^58^, we tested whether frame brightness could explain its relation to anxiogenicity. Pupil diameter tracked frame brightness at a lag of 0.48 s (mean *r* = −0.30, 16 of 16 patients negative, Wilcoxon *p* = 3.1 × 10^−5^); at that lag, anxiogenicity and frame brightness correlated at *r* = −0.08. With frame brightness regressed out of both series, the anxiogenicity–pupil correlation was 0.258 (16 of 16 patients positive, Wilcoxon *p* = 3.1 × 10^−5^; Materials and Methods 2.3).

### 3.2. Anxiogenicity broadly modulates LFP power, but does not increase single-unit firing rates

Having validated anxiogenicity against two independent readouts, we asked whether it changed the overall level of neural activity, measured as single-unit firing rate and LFP band power. Recordings covered the amygdala, hippocampus, anterior cingulate cortex (ACC), pre-supplementary motor area (preSMA) and ventromedial prefrontal cortex (vmPFC) of both hemispheres (Figure 2A; Table 1). They comprised 833 neurons on 105 of the 150 microwire bundles and the macro contact closest to each bundle (150 in total). Figure 2B shows these signals in one patient during a 40 s segment in which anxiogenicity reached the upper third.

**Figure 2.**
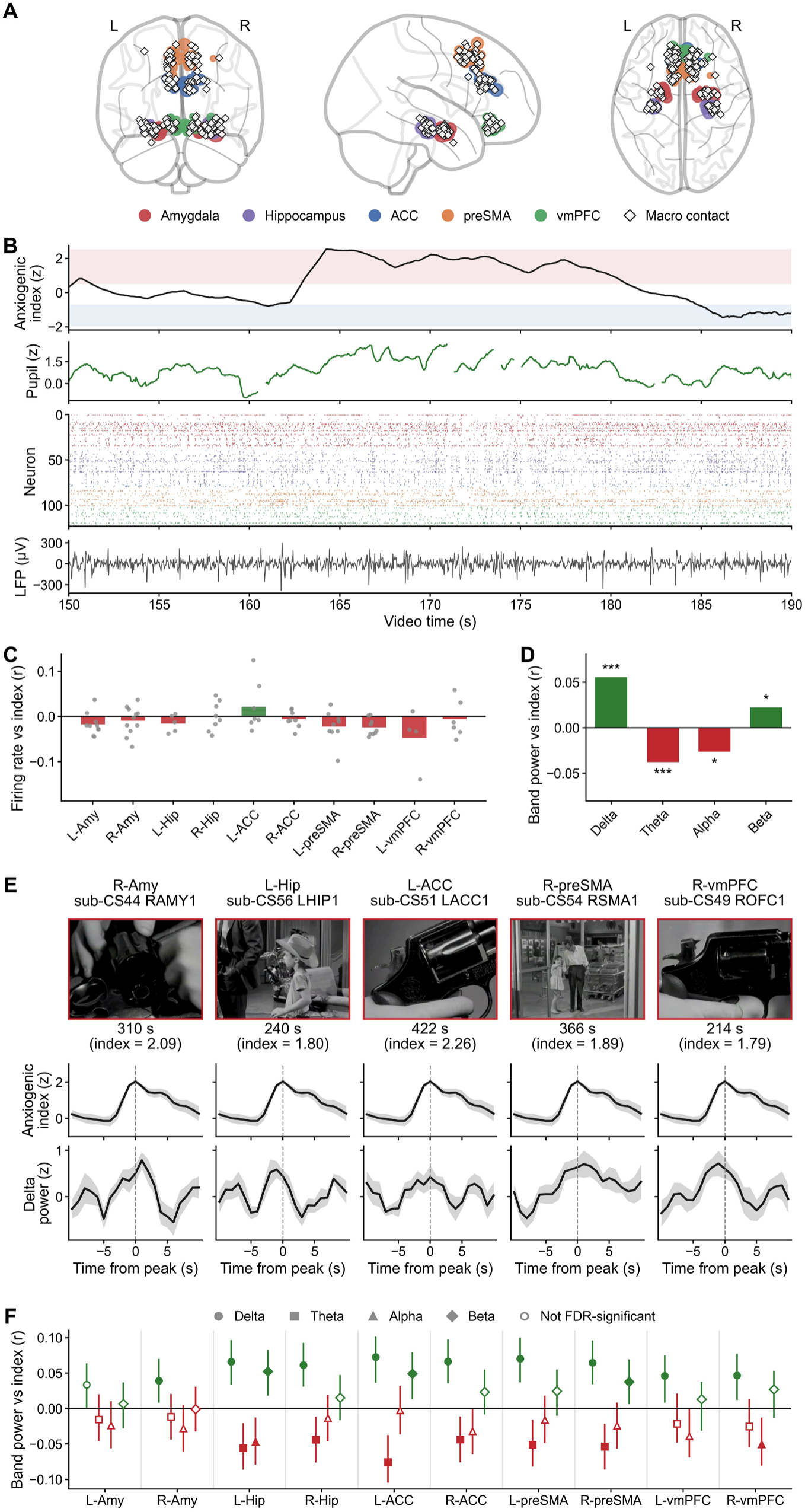
Recording sites, firing rate and band power. (A) Microwire bundles that yielded neurons (circles; area proportional to the number of neurons, color by structure) and the in-region macro contact of each bundle (diamonds), in MNI space. (B) Example of 40 s of the first viewing in one patient (sub-CS54, 150–190 s): the anxiogenic index with its thirds, the patient’s pupil diameter, the spikes of the patient’s 123 neurons colored by structure, and the R-Hip macro contact (RHIP1, 1–30 Hz). (C) Each point is one patient’s mean per-neuron correlation between firing rate and anxiogenicity, bars are the region mean, restricted to patients with at least three neurons in the region. No region survives FDR correction across the 10 regions. (D) Mixed-model correlation between 1/f-normalized band power and the anxiogenic index, pooled over all 150 macro contacts in 16 patients; * *p* < 0.05, *** *p* < 0.001. (E) Example macro contacts, one per structure and patient: R-Amy (sub-CS44 RAMY1), L-Hip (sub-CS56 LHIP1), L-ACC (sub-CS51 LACC1), R-preSMA (sub-CS54 RSMA1) and R-vmPFC (sub-CS49 ROFC1). Top, the video frame at the anxiogenic peak with the highest delta power for that contact, with its video time and anxiogenicity value. Middle, the anxiogenic index around the seven anxiogenic peaks of the video (local maxima above the 90th percentile of anxiogenicity, at least 15 s apart). Bottom, 1/f-normalized delta power of the contact around the same peaks (1–4 Hz, 1 s bins, *z*-scored across the video and smoothed with a 3 s window for display). Lines are the mean over the seven peaks and shading is the SEM. In each structure, the example is the contact with the highest delta power within 2 s of the peaks, among regions with an FDR-significant delta effect in (F), with each patient used once. (F) Mean correlation over contacts between 1/f-normalized band power and the anxiogenic index, with the mixed-model 95% confidence interval, for each lateralized region and band (marker shape). Green, positive correlation; red, negative correlation. Filled markers survive FDR correction across the 40 region-band combinations; hollow markers do not.

Firing rate did not increase with anxiogenicity in any region. For each of the 833 neurons, we correlated spike counts in 1 s bins with anxiogenicity and averaged the correlations over each patient’s neurons within a region (Table 1; Materials and Methods 2.5). Across patients, no lateralized region showed a significant correlation after FDR correction (all *q* ≥ 0.20; Table S10; Figure 2C). Mean correlations were negative in 8 of the 10 regions, most consistently in the preSMA (right preSMA, R-preSMA, mean *r* = −0.0239, uncorrected *p* = 0.020; both hemispheres pooled, negative in 13 of 14 patients, *p* = 0.002). Across neurons, the mean correlation was significantly below zero in four regions, including the left amygdala (L-Amy; *r* = −0.016, sign-flip *p* = 0.007) and the left hippocampus (L-Hip; *r* = −0.021, *p* = 0.010), and significantly above zero in none. Individual neurons could follow anxiogenicity, but in opposite directions: 31 of 833 neurons (3.7%) increased their rate significantly and 46 (5.5%) decreased it, compared with the 2.5% expected by chance in each direction (binomial *p* = 0.021 and *p* < 0.001). The right hippocampus (R-Hip) had the largest fraction of such neurons (14 of 90), of which 5 increased and 9 decreased their rate. These opposite changes did not add up to a higher rate in any region. Mutual information between rate and anxiogenicity, which can detect a relation of any shape, exceeded its circular-shift null no more often than expected by chance, either overall (42 of 833 neurons at *p* < 0.05) or in any region. The same held for each of the seven features (0 of 70 region-by-feature combinations after FDR correction; Figure S5).

A neuron’s spiking could also precede changes in anxiogenicity due to patients’ anticipation, or follow these changes due to patients’ response to the anxiogenic context, which a correlation at zero lag would miss. Repeating the correlation at lags from −10 to +10 s did not reveal a rate code either (Materials and Methods 2.5). Although 56 of 833 neurons (6.7%) were significant at some lag (5% expected by chance; binomial *p* = 0.017), their peak lags were spread across negative, near-zero and positive lags. Positive and negative correlations were equally frequent, and no region survived FDR correction (Figure S6A, B).

In contrast to firing rate, band power relative to the aperiodic background changed consistently with anxiogenicity across the 150 in-region macro contacts (Figure 2D; Tables S3 and S4; Materials and Methods 2.4). Because each lateralized region contributed 13 to 16 contacts, we first pooled all contacts. As anxiogenicity increased, delta power increased (*r* = +0.056, *p* = 4.07 × 10^−9^), theta and alpha decreased (*r* = −0.038, *p* = 4.21 × 10^−4^; *r* = −0.026, *p* = 0.017), and beta increased (*r* = +0.022, *p* = 0.019). Figure 2E shows normalized delta power around the video’s seven anxiogenic peaks for one contact per structure. By lateralized region, 20 of 40 region-by-band combinations survived FDR correction; delta was positive in all 10 regions and FDR-significant in 9 (Figure 2F). Without 1/f normalization, delta power did not change (*r* = +0.015, *p* = 0.094), whereas theta (*r* = −0.045, *p* = 5.2 × 10^−4^), alpha (*r* = −0.047, *p* = 1.3 × 10^−4^) and beta power decreased (*r* = −0.059, *p* = 6.7 × 10^−10^; Table S3). Without this step, power was significantly related to anxiogenicity in 24 of the 40 combinations after FDR correction (none in delta). The spectrum therefore steepened with anxiogenicity, in 15 of 16 patients, because power above 4 Hz decreased, not because delta power increased. Band power changes led anxiogenicity by about 1 s (delta *q* < 0.05 in 7 of 10 regions; Figure S6C), whereas pupil diameter, the positive control, peaked at zero lag (Figure S6D).

### 3.3. Anxiogenicity uniquely modulates spike-field coupling in the hippocampus and amygdala

Although anxiogenicity modulated LFP band power across the recorded regions, it did not increase average single-unit firing rates. Neurons can, however, encode internal state through the timing of their spikes relative to local oscillations, measured as spike-field coupling^75,86,87^, even without a change in overall rate. This phase coupling has also been proposed as a mechanism by which oscillations coordinate communication between neuronal groups^86,88^. In sensory cortex, firing phase relative to slow field oscillations carries information about natural movies and sounds that spike counts do not^89–91^. In the human medial temporal lobe, it has been linked to memory and navigation^92–95^, and in rodents, the theta phase locking of prefrontal and amygdala neurons changes with anxiety and safety^19,22^. We therefore tested whether spike-field coupling varied with anxiogenicity.

We quantified spike-field coupling as the *z*-scored pairwise phase consistency (zPPC) between each neuron’s spikes and the LFP of the nearest in-region macro contact, separately in the upper and lower thirds of anxiogenicity (Materials and Methods 2.6). Three of the 40 lateralized region-by-band combinations were significant, all in the amygdala and hippocampus (Figure 3A, B; Table 2; Table S11; Figure S7). Coupling was higher during high- than low-anxiogenicity periods for R-Hip theta (79 neurons, high-minus-low zPPC difference +0.57, permutation *p* = 0.012) and L-Hip delta (58 neurons, +0.42, *p* = 0.028), and lower for right amygdala (R-Amy) delta (108 neurons, −0.62, *p* = 0.004). Spike counts did not differ between periods for R-Hip theta (*p* = 0.72) or R-Amy delta (*p* = 0.34) and were lower during high anxiogenicity for L-Hip delta (*p* = 0.002; Wilcoxon signed-rank test across neurons). At the patient level, R-Amy delta was significant (*p* = 0.002); for R-Hip theta and L-Hip delta, too few patients contributed three or more neurons for the test to be informative (*p* = 0.219 and *p* = 0.250; Table 2). Across the 8 hypothesized combinations of the amygdala and hippocampus in delta and theta, R-Amy delta (*q* = 0.032) and R-Hip theta (*q* = 0.048) survived FDR correction, but L-Hip delta did not (*q* = 0.075); across all 40 combinations, none of the three did (*q* = 0.24, 0.37 and 0.16). R-Amy delta remained significant when each of its 13 patients was left out in turn (*p* ≤ 0.018), whereas R-Hip theta lost significance without sub-CS54 (*p* = 0.44) and L-Hip delta without sub-CS48 or sub-CS54 (*p* = 0.15 and *p* = 0.14).

**Figure 3.**
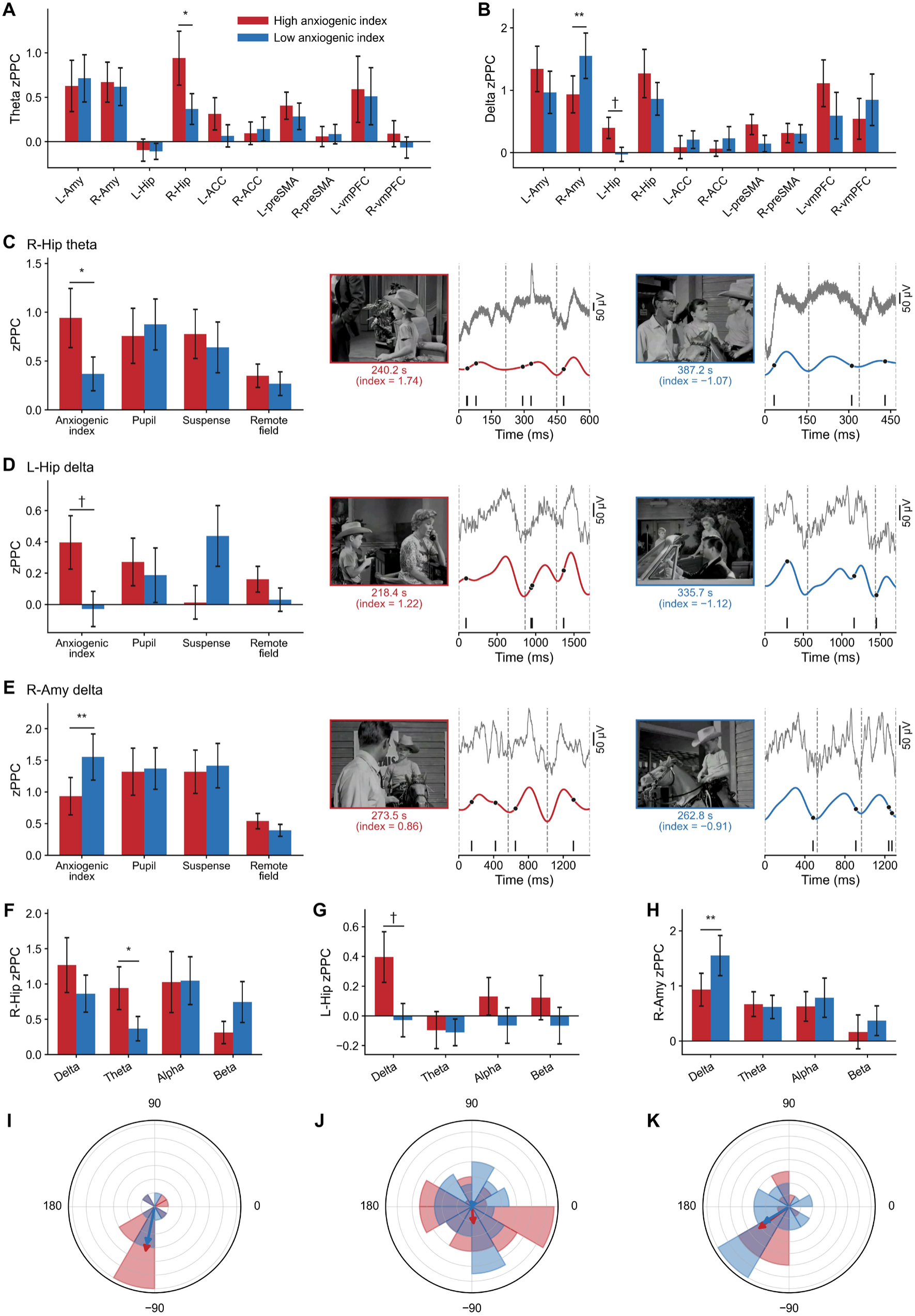
Spike-field coupling by lateralized region and band, its specificity to anxiogenicity and to the in-region macro field, and the preferred phase. (A) Theta zPPC during high-anxiogenicity (red) and low-anxiogenicity (blue) periods across the 10 lateralized regions. Bars are means and error bars SEM across neurons. R-Hip is the only region with a significant difference in theta. (B) The same in delta: coupling is higher in high-anxiogenicity periods in L-Hip and higher in low-anxiogenicity periods in R-Amy. (C–E) The three significant regions and bands: (C) R-Hip theta, (D) L-Hip delta and (E) R-Amy delta. Left, zPPC during high and low thirds defined by the anxiogenic index, by the patients’ pupil diameter or by the independent cohort’s suspense ratings, and zPPC of the same neurons on the macro contacts of the patient’s other regions, averaged over regions (remote field; C, *n* = 79, 78, 77 and 79 neurons; D, 58, 58, 58 and 58; E, 108, 108, 105 and 108). Right, an example neuron from each region and band (C, sub-CS54 RHIP5; D, sub-CS48 LHIP1; E, sub-CS55 RAMY1) in a high-anxiogenicity (red) and a low-anxiogenicity (blue) window of three cycles. Each window shows the video frame at its center with video time and anxiogenicity value, the raw macro LFP (gray; 60 Hz line noise removed for display), the band-passed LFP (color) with the spikes on it (black dots), and the spike times (ticks). Dashed lines mark the troughs that start and end each cycle. Scale bars, 50 µV. In D, both windows are at the 90th percentile of the per-window locking score (the mean cosine of the spike phases relative to the neuron’s preferred phase) in their condition. (F–H) zPPC during high and low anxiogenicity in all four bands for R-Hip (F), L-Hip (G) and R-Amy (H). (I–K) Preferred phase of the population as a circular histogram, with group mean vectors whose length is proportional to the resultant; the locked subset is shown for R-Hip theta (I) and R-Amy delta (K) and all neurons for L-Hip delta (J), where too few are individually locked to support the subset test. 0° is the field peak, ±180° the trough, +90° the falling edge and −90° the rising edge. * *p* < 0.05, ** *p* < 0.01, sign-flip permutation test across neurons on the high-minus-low difference; † *p* < 0.05 before, but not after, FDR correction across the 8 hypothesized combinations (*q* = 0.075).

**Table 2.** The three spike-field coupling effects and their controls (split into thirds, first viewing). Each control changes one element and holds all others fixed: the series that defines the high and low thirds (anxiogenic index, the pupil diameter averaged over the patients or the mean suspense rating of the independent cohort) or the field (the in-region macro contact or the mean over the macro contacts of the patient’s other regions). The group test is the sign-flip permutation test across neurons on the high-minus-low difference; the patient-level row is the Wilcoxon signed-rank test across patients with at least three neurons, underpowered in the hippocampus. Local minus remote is the difference between the change on the in-region macro field and its mean over the remote fields.

| **Region and band** | **Test** | **Neurons** | **High - low** | ***p*** |
|---|---|---|---|---|
| R-Hip theta | Anxiogenic index, in-region macro field | 79 | +0.573 | 0.012 |
|  | Anxiogenic index, patient level | 7 patients |  | 0.219 |
|  | Thirds defined by pupil diameter | 78 | −0.116 | 0.563 |
|  | Thirds defined by suspense | 77 | +0.138 | 0.352 |
|  | Local minus remote fields | 79 | +0.526 | 0.035 |
| L-Hip delta | Anxiogenic index, in-region macro field | 58 | +0.425 | 0.028 |
|  | Anxiogenic index, patient level | 4 patients |  | 0.250 |
|  | Thirds defined by pupil diameter | 58 | +0.084 | 0.740 |
|  | Thirds defined by suspense | 58 | −0.424 | 0.073 |
|  | Local minus remote fields | 58 | +0.277 | 0.194 |
| R-Amy delta | Anxiogenic index, in-region macro field | 108 | −0.620 | 0.004 |
|  | Anxiogenic index, patient level | 10 patients |  | 0.002 |
|  | Thirds defined by pupil diameter | 108 | −0.050 | 0.863 |
|  | Thirds defined by suspense | 105 | −0.097 | 0.725 |
|  | Local minus remote fields | 108 | −0.818 | 0.0003 |

To test whether the coupling changes followed anxiogenic content rather than putative arousal or rated suspense, we defined the high and low thirds by the pupil diameter averaged over the patients or by the mean suspense rating, for the same neurons and contacts. Neither reproduced the three effects (all *p* ≥ 0.073; Table 2; Figure 3C–E, with example traces at right), and compared directly with the anxiogenicity split, the pupil split differed for R-Hip theta (*p* = 0.004) and the suspense split for L-Hip delta (*p* = 0.002). To test whether the changes were local, we paired the same neurons with the macro contacts of the patient’s other regions, where none of the three effects appeared (R-Hip theta +0.08, *p* = 0.36; L-Hip delta +0.13, *p* = 0.21; R-Amy delta +0.15, *p* = 0.16; Figure 3C–E; Materials and Methods 2.6). The local-minus-remote difference was significant for R-Hip theta (+0.53, *p* = 0.035) and R-Amy delta (−0.82, *p* = 0.0003) but not for L-Hip delta (+0.28, *p* = 0.19; Table 2).

We then asked whether each effect was specific to its band, and whether anxiogenicity shifted the phase at which neurons fired or only how strongly they locked to it. Within R-Hip, the coupling effect was confined to theta (delta, +0.41, *p* = 0.29; alpha, −0.02, *p* = 0.95; beta, −0.43, *p* = 0.14; Figure 3F; Table S11). The two delta effects were similarly specific to their band. In L-Hip, theta was +0.01 (*p* = 0.919), alpha +0.20 (*p* = 0.203) and beta +0.19 (*p* = 0.316); in R-Amy, theta was +0.05 (*p* = 0.832), alpha −0.16 (*p* = 0.532) and beta −0.20 (*p* = 0.189; Figure 3G, H).

Among individually phase-locked R-Hip neurons, preferred phases were concentrated during high-anxiogenicity periods (13 neurons, mean phase −101°, *R* = 0.59, Rayleigh *p* = 0.009) but not during low-anxiogenicity periods (8 neurons, *R* = 0.51, *p* = 0.13; Figure 3I; Table S12). L-Hip delta phases of all 58 neurons were concentrated during high anxiogenicity (mean phase −84°, *R* = 0.26, Rayleigh *p* = 0.018) and dispersed during low anxiogenicity (*R* = 0.04, *p* = 0.91; Figure 3J). In R-Amy, fewer neurons were individually locked during high anxiogenicity, but the locked neurons kept a stable preferred phase (17 neurons at −144°, *p* = 0.014, high; 26 neurons at −147°, *p* = 0.011, low; Figure 3K).

The within-neuron high-minus-low shift in preferred phase is invariant to macro contact polarity. It was near zero and tightly clustered for both effects with enough locked neurons: +5° for R-Hip theta (*n* = 6, *R* = 0.91, Rayleigh *p* = 0.002) and −3° for R-Amy delta (*n* = 11, *R* = 0.87, *p* = 1.1 × 10^−5^). Anxiogenicity therefore modulated coupling strength and the number of locked neurons at a fixed preferred phase.

Stronger coupling could also arise if rising anxiogenicity reset the phase of the field, because neurons responding at the same moments would then fire at a similar phase. We therefore tested whether delta and theta phase became consistent within 1 s after the 60 steepest increases in anxiogenicity (Materials and Methods 2.7). Neither did, in any of the 8 hypothesized combinations, on the first viewing (smallest *q* = 0.54) or the second (smallest *q* = 0.68; Figure S8A–C). Scene cuts, in contrast, aligned delta phase in the hippocampus and amygdala of both hemispheres on both viewings (all *q* ≤ 0.021; Figure S8D, E), so the test could detect such an alignment. It was less sensitive in theta, where a reset with variable timing cannot be excluded.

Because the coupling changes were confined to the field of each neuron’s own region, we asked whether anxiogenicity also changed the interaction between the amygdala and the hippocampus (Materials and Methods 2.8). Coherence between their macro contacts exceeded the shifted-signal null in all 31 ipsilateral pairs in every band and in at least 29 of the 30 contralateral pairs, but it did not differ between high- and low-anxiogenicity epochs in any band (all *q* ≥ 0.42; Figure S9A–C). Coactivation and synchrony of the 1023 ipsilateral and 1135 contralateral neuron pairs did not differ either (patient-level test, smallest *q* = 0.078; Figure S9D, E).

### 3.4. A second viewing lessens or reverses the changes in spike-field coupling in the hippocampus and amygdala

Thirteen of the 16 patients watched the video a second time. Because anxiogenicity was computed from the stimulus, it was identical on both viewings, but the outcome was now known to participants. The second viewing therefore separates anxiogenic content from the sensory input that carries it: anxiety is directed at uncertain outcomes^1^, and suspense depends on not knowing how a story ends^30^, so a neural response that tracks anxiogenic content should change between viewings, whereas a response to the sensory properties of the frames, such as pupil constriction to light^58^, should not. Suspense can, however, persist when the outcome is known^96^.

The mean anxiogenicity–pupil correlation decreased from *r* = 0.285 to *r* = 0.176 (paired decrease 0.109; Wilcoxon *p* = 0.040; 10 of 13 patients decreasing; Figure 4A; Table 3). The correlation remained significant on the second viewing (12 of 13 positive, *p* = 4.9 × 10^−4^). Mutual information between anxiogenicity and pupil diameter decreased from a mean zMI of 2.01 to 0.85 (*p* = 0.021). The three-measure composite also decreased (0.094 to 0.007) and was not significant on the second viewing (*p* = 0.54; Table S2).

**Figure 4.**
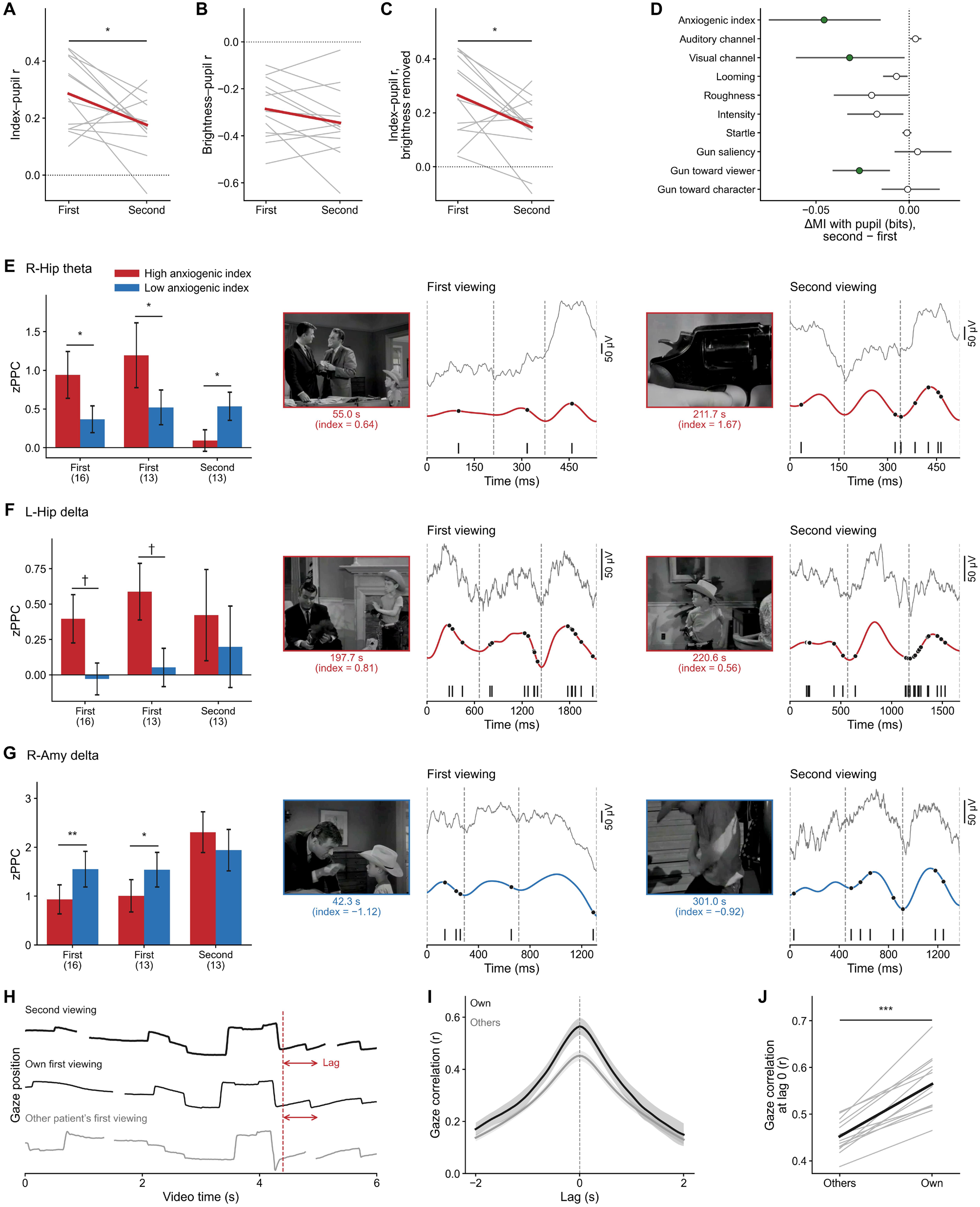
The second viewing of the same video. (A) Correlation between the anxiogenic index and pupil diameter on the first and second viewing, in the 13 patients who watched the video twice; gray lines are patients and the red line is the group mean. (B) Correlation between pupil diameter and the brightness of the frames 0.48 s earlier. (C) Anxiogenicity–pupil correlation with frame brightness removed from both series. (D) Change in the mutual information about pupil diameter from the first to the second viewing, for anxiogenicity, its two channels and its seven features; patient mean with bootstrap 95% confidence interval, filled where the Wilcoxon signed-rank test is significant. (E–G) Rows are (E) R-Hip theta, (F) L-Hip delta and (G) R-Amy delta. Left, zPPC during high (red) and low (blue) anxiogenicity in three groups: the first viewing in all 16 patients, the first viewing in the 13 patients who watched the video twice, and the second viewing in those 13 patients (E, *n* = 79, 55 and 55 neurons; F, 58, 46 and 25; G, 108, 96 and 92). Bars are means and error bars SEM across neurons. Right, an example neuron followed across both viewings, shown in a three-cycle window on the first and on the second viewing, in the condition that carries the effect: high anxiogenicity in E and F, low anxiogenicity in G. Each window shows the video frame at its center with video time and anxiogenicity value, the raw macro LFP (gray; 60 Hz line noise removed for display), the band-passed LFP (color) with the spikes on it (black dots), and the spike times (ticks); dashed lines mark the troughs that start and end each cycle; scale bars, 50 µV. Neurons can be followed across viewings only in the three patients who completed both viewings on the same day and whose two sessions were spike-sorted together (sub-CS41, sub-CS43, sub-CS62). The neurons shown are sub-CS43 RHIP5 (E), sub-CS43 LHIP5 (F), the only L-Hip neuron that could be followed across viewings, and sub-CS62 RAMY1 (G). (H) Schematic of the gaze comparison: horizontal gaze of sub-CS43 on the second (top) and first (middle) viewing and of sub-CS54 on the first viewing (bottom), over the same 6 s of the video. Second-viewing gaze was correlated with each first-viewing trace at different lags. (I) Cross-correlation of second-viewing gaze with the patient’s own first-viewing gaze (black) and with the other patients’ first viewings (gray), horizontal and vertical averaged; mean and 95% confidence interval over the 13 patients; positive lags mean the second viewing is earlier. (J) The same at lag 0 for each patient. * *p* < 0.05, ** *p* < 0.01, *** *p* < 0.001; A–C and J, Wilcoxon signed-rank test; E–G, sign-flip permutation test across neurons on the high-minus-low difference; † L-Hip delta, *p* < 0.05 but not significant after FDR correction on the first viewing (Figure 3).

**Table 3.** First versus second viewing. The between-viewing test uses the 13 patients with both viewings: Wilcoxon signed-rank tests for patient-level measures, a paired contact-level model for band power and, for neurons, a mixed model with a patient random intercept. Coupling values give the neurons in parentheses. The gaze row compares second-viewing gaze with the patient’s own and with the other patients’ first viewings at lag 0, so it has no first-viewing value. Every coupling effect is present on the first viewing, including when it is restricted to the same 13 patients, and absent or reversed on the second. Second-viewing values and the between-viewing tests use the LFP with the repeated stretches deleted; first-viewing coupling values are those of Figure 3, whose neurons the deletion does not affect.

| **Measure** | **First viewing, 16 patients** | **First viewing, 13 patients** | **Second viewing, 13 patients** | **Between viewings *p*** |
|---|---|---|---|---|
| Anxiogenicity–pupil *r* | 0.274 | 0.285 | 0.176 | 0.040 |
| Anxiogenicity–pupil *r*, frame brightness removed | 0.258 | 0.265 | 0.146 | 0.048 |
| Frame brightness-pupil *r* | −0.303 | −0.286 | −0.345 | 0.168 |
| Anxiogenicity–pupil zMI | 1.87 | 2.01 | 0.85 | 0.021 |
| Anxiogenicity–pupil MI (bits) | 0.070 | 0.077 | 0.031 | 0.017 |
| Anxiogenicity–composite *r* | 0.079 | 0.094 | 0.007 | 0.006 |
| R-Hip theta zPPC, high - low | +0.573 (79) | +0.673 (55) | −0.442 (55) | 0.012 |
| L-Hip delta zPPC, high - low | +0.425 (58) | +0.535 (46) | +0.224 (25) | 0.748 |
| R-Amy delta zPPC, high - low | −0.620 (108) | −0.536 (96) | +0.368 (92) | 0.021 |
| R-Amy delta, local minus remote | −0.818 | −0.815 | +0.184 | 0.015 |
| Delta power, pooled *r* | 0.056 | 0.062 | 0.047 | 0.204 |
| Neurons with rate correlated to anxiogenicity | 9.2% | 9.6% | 5.8% | 0.012 |
| Gaze correlation, own minus other patients |  |  | 0.112 (13 of 13) | 0.0002 |

Frame brightness was identical across viewings, and the pupil response to it did not change (*r* = −0.29 on the first vs. −0.34 on the second viewing, paired *p* = 0.17; variance explained by brightness 0.11 vs. 0.15, *p* = 0.17; Figure 4B). With frame brightness removed, the anxiogenicity–pupil correlation decreased from 0.265 to 0.146 (*p* = 0.048; Figure 4C). Of the 10 predictors of pupil diameter, the anxiogenic index lost the most information between viewings (0.077 to 0.031 bits, 11 of 13 patients decreasing, *p* = 0.017). Information from gun-toward-viewer (*p* = 0.010) and the visual channel (*p* = 0.048) also decreased significantly, although every predictor remained informative on the second viewing (all *p* ≤ 0.001; Figure 4D).

None of the three coupling effects was reproduced on the second viewing, although anxiogenicity was identical (Table 3; Figure 4E–G). In the same 13 patients, all three were significant on the first viewing (R-Hip theta +0.67, *p* = 0.030; L-Hip delta +0.54, *p* = 0.026; R-Amy delta −0.54, *p* = 0.011). On the second viewing, R-Hip theta reversed to −0.44 (*p* = 0.034), L-Hip delta decreased to +0.22 (*p* = 0.62) and R-Amy delta increased to +0.37 (*p* = 0.23). The between-viewing change was significant at the neuron level for R-Hip theta (*p* = 0.012) and R-Amy delta (*p* = 0.021), but not for paired patient means (*p* = 0.69 and *p* = 0.13). These changes were not explained by spike counts, which did not differ between viewings for any of the three effects (Mann–Whitney test, all *p* ≥ 0.22). They were not explained by the rhythms either, because delta and theta power followed anxiogenicity similarly on both viewings (delta, *r* = 0.062 vs. 0.047, paired *p* = 0.20; theta, *r* = −0.049 vs. −0.032, *p* = 0.19).

The coupling effects could also be absent on the second viewing if the patients looked at different parts of the video. We therefore tested whether each patient’s gaze retraced their own first viewing^97,98^ (Materials and Methods 2.9). At the same video moment, second-viewing gaze was closer to the patient’s own first-viewing gaze than to other patients’ in all 13 patients (gaze correlation at lag 0, 0.56 vs. 0.45, *p* = 0.0002), peaking at a lag of 0 ms (median; range −30 to 30 ms; Figure 4H–J). This difference disappeared when the first viewing was shifted by several minutes. The patients therefore looked at the same parts of the video on both viewings. Together with the weaker anxiogenicity–pupil relation, the absence of the coupling effects is more consistent with a less anxiogenic second viewing than with a change in what the patients attended to.

Across the other analyses (Table S13), the fraction of neurons whose firing rate correlated with anxiogenicity decreased from 9.6% to 5.8%, close to the 5% expected by chance (*p* = 0.012). Band power tracked anxiogenicity on both viewings (18 and 10 of the 40 region-by-band combinations after FDR correction). The local specificity of R-Amy delta coupling was absent on the second viewing (local minus remote −0.81 vs. +0.18, *p* = 0.015).

## 4. Discussion

Tracking an anxiogenic context is an adaptive function of the brain that can be hijacked by psychiatric disorders. Identifying the neuronal mechanism underlying this function could help guide the development of targeted therapeutic approaches for such disorders. To probe this mechanism, we analyzed *in vivo* neuronal activity in neurosurgical patients watching a video meant to naturalistically elicit anxiety: Alfred Hitchcock’s “Bang! You’re Dead”. By constructing a stimulus-driven, multimodal metric of the video’s anxiogenicity, validated against pupil diameter and independent suspense ratings, we found broad changes in LFP power but minimal consistent alteration of single-neuron firing rates. However, the video’s anxiogenicity consistently altered the timing of neuronal spiking relative to low-frequency oscillations, specifically in the hippocampus and amygdala. This pattern diminished or reversed upon second viewing, when participants knew what to expect, suggesting that the coordination of spike timing tracked anxiogenic context in the hippocampus and amygdala. These results provide evidence for a single-neuron correlate in humans of the encoding of anxiogenic experience.

The hippocampal effects agree with rodent work and extend it to human experience. In rodents, anxiety states are reflected in ventral hippocampal activity^11–14,18,19,21^, and ventral hippocampal neurons scale their firing with the anxiogenic situation, acting as an “anxiometer”^15^. In humans, the anterior hippocampus, where most of the hippocampal electrodes of epilepsy patients are located^99^, as in this dataset, is the human analogue of this region^100^ and is much larger than in rodents^99^. Low-frequency hippocampal LFPs track experimentally induced anxiety^101,102^. We found that single neurons of the human hippocampus also follow the level of anxiogenicity, through the timing of their spikes. Tracking how anxiogenic a situation is may therefore be a conserved function of the hippocampus, shared by a mouse on an exposed track and a person following a story.

We had hypothesized that amygdala spiking would be strongly yoked to anxiogenicity. This structure modulates anxiety in rodents^10^, and its neurons signal emotional content in humans^48,49^, so increased firing rates or stronger coupling might have been predicted. Instead, R-Amy neurons locked less strongly to delta as anxiogenicity increased. Work in mice offers a possible explanation. Basolateral amygdala neurons become entrained to prefrontal theta when an animal recognizes that it is safe^22^, and fear and safety engage competing rhythms in this structure^23^. Coupling to a slow rhythm may thus mark relative safety, and anxiogenic moments may release amygdala neurons from it. The comparison has limits: the rhythm in mice was theta rather than delta, and prefrontal and amygdala neurons lock to a 4 Hz rhythm during freezing^24^. Freezing, however, is a response to immediate danger, which patients in this study did not face. In addition, the recordings could not resolve the nuclei of the amygdala, which play distinct roles in anxiety in rodents^8,9^, and this may explain part of the difference from the rodent literature.

In contrast to rodent studies, the spike timing of medial frontal neurons did not change with anxiogenicity. In rodents, frontal theta becomes more synchronous with that of the ventral hippocampus when the animal faces an anxiogenic place^19^, and blocking this input reduces anxiety-like behavior^20^. Here, the electrodes sampled the ACC, preSMA and vmPFC, which correspond only in part to the rodent medial prefrontal cortex. The situations also differ: prefrontal theta in mice predicts avoidance^19^, whereas here patients watched a danger that they could neither approach nor avoid. Prefrontal spike timing may change when anxiety has to guide a decision.

In animals, the hippocampus, amygdala and medial prefrontal cortex also respond when an aversive event is observed. Hippocampal neurons respond when another rodent receives shocks^103,104^, and ventromedial prefrontal neurons are activated or suppressed by another mouse’s fear while also representing the observer’s own freezing^105^. Rat amygdala neurons fire in opposing patterns to recorded calls associated with negative and positive states, even when the calls elicit no freezing^106^. In monkeys watching videos of other monkeys, amygdala neurons respond to emotional expressions, most strongly to screams^107^, and amygdala and hippocampal LFP power changes when the viewer follows the gaze of an aggressive individual^108^. These studies examined responses to discrete events, such as a shock, a call or a display, or the learning of a defensive behavior. Here, the anxiogenicity of the observed situation changed continuously and required no action, and amygdala and hippocampal neurons followed it through the timing of their spikes.

The two effects that survived correction for multiple comparisons, R-Hip theta and R-Amy delta, were both in the right hemisphere. L-Hip delta was significant only before correction, and L-Amy coupling did not change. Previous human work does not favor one side, as fear or anxiety have been related to the right amygdala^36^ and to both the left^101^ and the right^102^ hippocampus. This asymmetry remains to be confirmed in a larger cohort.

Our central finding is that anxiogenic context changed when neurons fired more than how much they fired. In the human medial temporal lobe, spike timing relative to slow oscillations has mainly been linked to memory and navigation. Tight theta locking during learning predicts memory strength^93^, spike phase can encode a navigational goal without a change in rate^94^, and spatially tuned neurons fire at progressively earlier theta phases^95^. During short movie clips, such phase precession carries information about memory success that complements firing rate^109^. We extend this temporal code to naturalistic anxiogenic content, and in doing so connect it with rodent anxiety, where the timing of amygdala spikes relative to theta separates safety from danger^22^. Spike timing thus offers a measure of neural encoding that may extend to anxiety-related states and can be compared directly across species.

Why would the brain represent a salient, continuously evolving anxiogenic context in the timing of its spikes? A timing code offers two advantages. First, it leaves firing rate free for other information. Amygdala neurons use their rate to signal the emotion in a face^48,49^, and in the rodent hippocampus rate and phase can carry independent variables^110^. Context expressed in timing could be added to such signals without altering them, and codes that combine timescales carry more information^90,91^. Second, spikes aligned to a shared rhythm reach their targets together and can influence them more than the same number of scattered spikes^86,88^. The brain could thus change the weight of hippocampal and amygdala output according to the situation, without changing the overall amount of activity.

The changes occurred in low-frequency rhythms: delta and theta. These oscillations are closely tied to emotion and memory. Delta oscillations have been linked to motivational salience^111^, and theta oscillations to directed amygdala–hippocampal interactions for salience in humans^51^. In rodents, hippocampal theta is altered by anxiolytic drugs^17^ and synchronizes with amygdala theta during fear memory retrieval^21^. The two bands may also correspond across species: human hippocampal rhythms that resemble rodent theta are slower, at about 1–4 Hz^112^, and those near 3 Hz are more prevalent in the anterior hippocampus^113^. The L-Hip delta effect may therefore be a human counterpart of the theta effects reported in rodents. Coupling could not be explained by the prevalence of the oscillation (for example, theta power decreased with anxiogenicity while R-Hip theta coupling increased). Nor did increases in anxiogenicity align delta or theta phase across events, as scene cuts did (Figure S8).

Anxiogenicity modulated activity within the amygdala and hippocampus, but not between them. Amygdala–hippocampal coherence, a proposed biomarker of mood over days^45,46^, did not change with anxiogenicity in any band, although the two structures were coupled throughout the video. The coactivation and synchrony of amygdala–hippocampal neuron pairs, analyzed as in rodent studies of emotional memory^78^, also did not change (Figure S9). The anxiogenicity of the video varied over seconds and required no choice, whereas these measures may follow slower states, such as mood over hours to days, or precede a behavioral choice, as in mice^46^.

This difference in timescale may also explain why such effects had not been reported. Previous intracranial studies of anxiety in humans related neural activity to self-reported mood^45,47^, to discrete aversive stimuli such as fearful faces^51^, or to decisions to approach or avoid^114^. These paradigms do not follow a situation whose anxiogenicity rises and falls over seconds while a person only watches. The video provided such a situation as a naturalistic, multimodal stimulus, and we measured its anxiogenicity continuously and from the stimulus itself.

The same video has been studied before. In healthy viewers, it synchronized frontal and parietal activity according to its executive demands^32^, and brain responses became more similar across viewers as suspense increased^41^. In a large cohort, the coupling between the amygdala and prefrontal cortex followed suspense more closely in less anxious viewers^42^. These studies identify the networks that a story engages and relate them to ratings of its suspense or executive demands. Here, recordings show how single neurons behave in two structures central to anxiety, and the anxiogenic index measures when, and through which audio and visual cues, the story becomes anxiogenic. Because the anxiogenic index requires only the video, it can now be applied to these existing functional imaging datasets, including scans of patients from the present dataset^65^, to test whether brain-wide activity follows anxiogenic context as spike timing does.

Computing the anxiogenic index from the stimulus alone avoided circularity, and two independent readouts validated it: suspense ratings and the patients’ own pupil diameter. Yet neither readout reproduced the coupling effects when it took the place of the anxiogenic index. Both depend on more than the content of the video: the pupil also responds to light^58^, and a rating reflects the judgment and the delay of the rater^56,57^. The anxiogenic index combines cues that carry anxiety at different moments of a narrative. The most informative single feature was visual for the pupil and acoustic for suspense, whereas the anxiogenic index carried more information than either channel about both readouts.

**The second viewing offered a direct test of the link with anxiety, which should diminish once the outcome is known. Because the audiovisual content, and hence anxiogenicity, was identical on the second viewing, the absence of the coupling effects on that viewing cannot be attributed to stimulus properties.** It is consistent with an anxious state bound to an unresolved outcome^1^ and with a hippocampal contribution that ties affective significance to a particular context, not to stimulus features^115^. The pupil response to brightness was unchanged, whereas the pupil component that tracked anxiogenicity beyond frame brightness decreased significantly.

Our analysis of this existing dataset opens several avenues for new studies. The recordings come from patients with epilepsy, with electrodes placed for clinical need^44^; noninvasive recordings in healthy viewers, analyzed with the same anxiogenic index, will show how far the results generalize. Adding subjective suspense ratings and a trait questionnaire would reveal whether spike timing follows what a person feels, and whether it differs in anxious individuals, as amygdala–prefrontal connectivity does during this video^42^. The interval between the two viewings ranged from the same day to three days, and controlling it would show how long knowledge of the outcome shapes the response.

More broadly, this work places human experience and rodent circuits on common ground. If anxiogenic context is expressed in the timing of spikes in the amygdala and hippocampus, measures that average activity over time may miss part of it, and treatments that act on neural timing, not simply on the amount of activity, may reach it more directly. Anxiety becomes maladaptive when it no longer fits the situation. Measuring how closely neurons follow the situation is a step toward understanding how that fit is lost, and how it might be restored.

## Supporting information

All supplementary files

## CRediT author contributions

Carlo Cerquetella: Conceptualization, Methodology, Software, Formal analysis, Investigation, Data curation, Writing – original draft, Visualization. Salman E. Qasim: Conceptualization, Methodology, Formal analysis, Supervision, Funding acquisition, Writing – review and editing.

## Ethics

This study is a secondary analysis of the publicly available, de-identified DANDI:000623 dataset^65^. The original recordings were obtained under the ethical approvals and written informed consent reported in that publication; no new data were collected for the present work.

## Data and code availability

This work is a secondary analysis of publicly available data. All neural, eye-tracking and behavioral data are from DANDI:000623, “Data for: Multimodal single-neuron, intracranial EEG, and fMRI brain responses during movie watching in human patients”, collected and released by Keles et al.^65^ and available at https://dandiarchive.org/dandiset/000623 under a Creative Commons Attribution 4.0 International license (CC-BY-4.0). We did not collect any of these data; they are reused here under the terms of that license, with attribution as given, and no endorsement by the original investigators is implied. The edited video was provided by the dataset’s authors, and the continuous suspense ratings are from the public repository of Schmälzle and Grall^41^. Analysis code for every result in this manuscript is available at https://github.com/CarloCerquetella/ProjectHitchcock (repository will be public upon publication). Derived data and intermediate results are available from the corresponding author on request.

## Acknowledgements

We thank the patients who took part in the original study. We thank Umit Keles, Ueli Rutishauser, Ralph Adolphs and their colleagues, who acquired the recordings and released them publicly as DANDI:000623. We are grateful to Umit Keles for providing the edited video stimulus, for confirming the alignment conventions between the local field potential and the spike and eye-tracking clocks, for identifying the single-unit quality-control criterion that reproduces the published counts, and for recovering the intervals between the two sessions from the experiment log sheet; and to Ueli Rutishauser for explaining how the electrode coordinates were derived and what localization information the release does and does not contain. We thank Ralf Schmälzle and Clare Grall for collecting the continuous suspense ratings, for making them openly available, and for correspondence about how they were recorded and resampled.

## AI use declaration

S.E.Q. used ChatGPT (OpenAI) for literature searches. C.C. used Claude Code (Anthropic), with the Claude Opus 5.5 model at its maximum effort setting, to check the analysis, the reported numbers, statistics and references against the analysis outputs and the cited sources, and to check and edit the text. The authors reviewed and verified all output and take full responsibility for the content of this article.

