## Supplementary material for "Low-frequency spike-phase coupling in the human amygdala and hippocampus tracks stimulus anxiogenicity": All supplementary files

Correspondence: cc2595@rwjms.rutgers.edu

### Supplementary figures

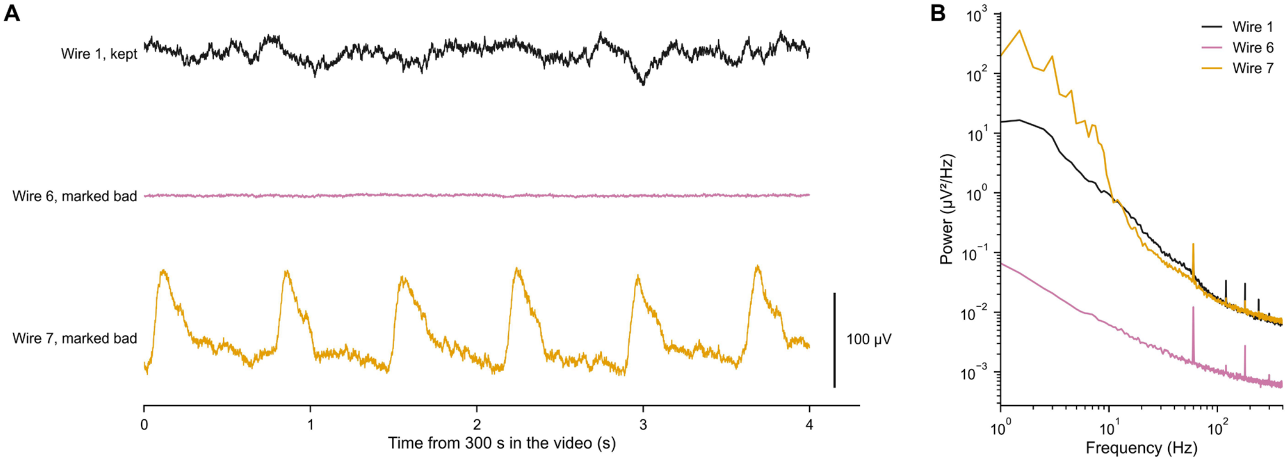


**Figure S1. Microwire channels marked bad on visual inspection.** (A) Four seconds of the released microwire LFP of three wires of one bundle (sub-CS42, left hippocampus, first viewing), on one scale: a kept wire (wire 1) and two wires marked bad, one flat (wire 6) and one with large rhythmic deflections that the kept wires do not show (wire 7). (B) Power spectra of the same wires over the video. Of the 95 wires marked bad, 62 are flat like wire 6 (root mean square below 1 µV, against a median of 41 µV over the 1129 kept wires), and 12 of the other 33 carry strong 60 Hz line noise.

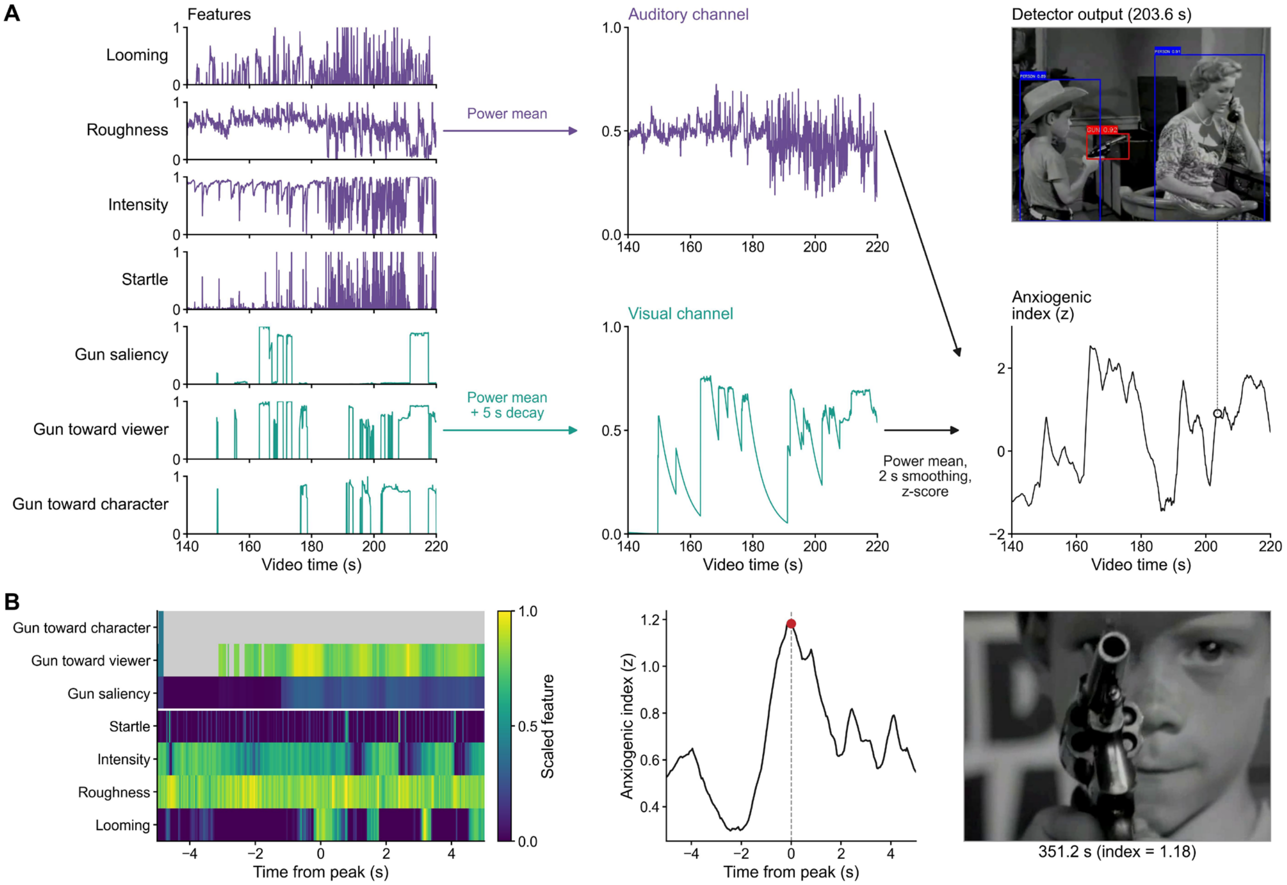


**Figure S2. Construction of the anxiogenic index.** (A) Construction over 140–220 s: the seven features on [0, 1], the auditory and visual channels and the resulting anxiogenic index, with the detector output at 203.6 s. (B) One moment of high anxiogenicity and its feature mixture: the features around the peak (left), the anxiogenic index around it (middle) and the frame at the peak (right); gray marks gun orientations that are undefined.

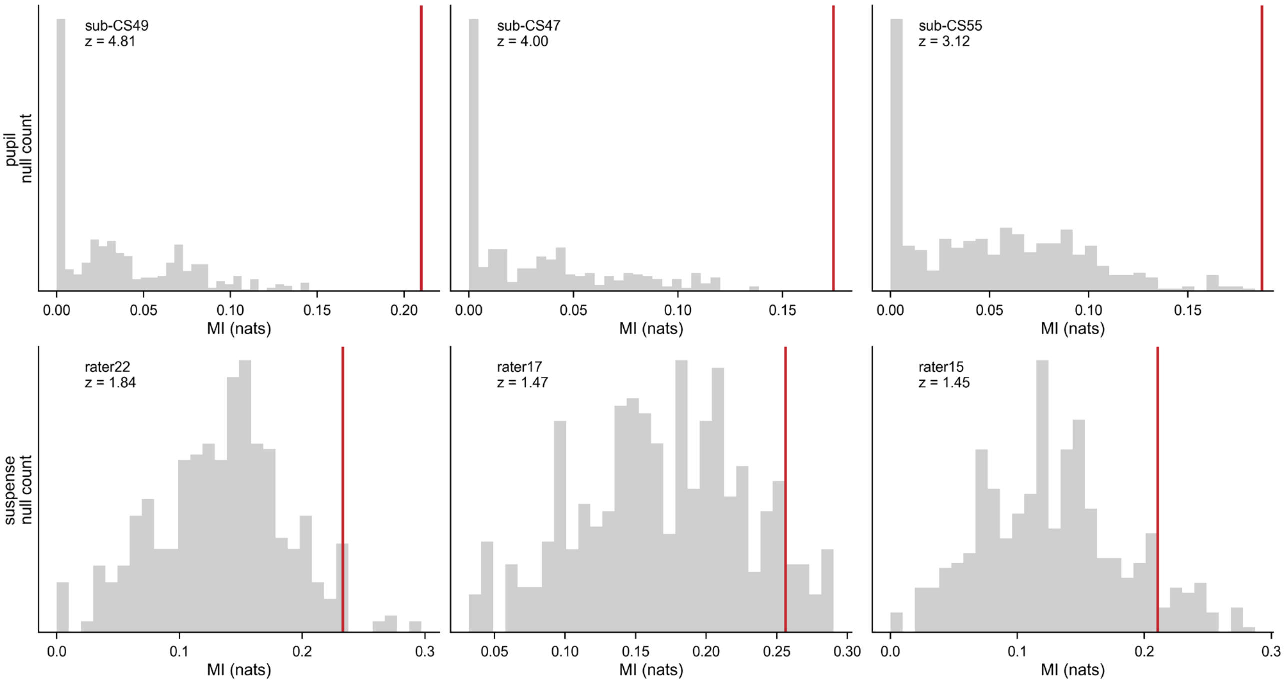


**Figure S3. Example permutation nulls for the mutual-information validation.** Gray, null distribution over 500 circular shifts; red line, empirical mutual information; shown for the three patients (pupil diameter, top) and raters (suspense, bottom) with the strongest effects.

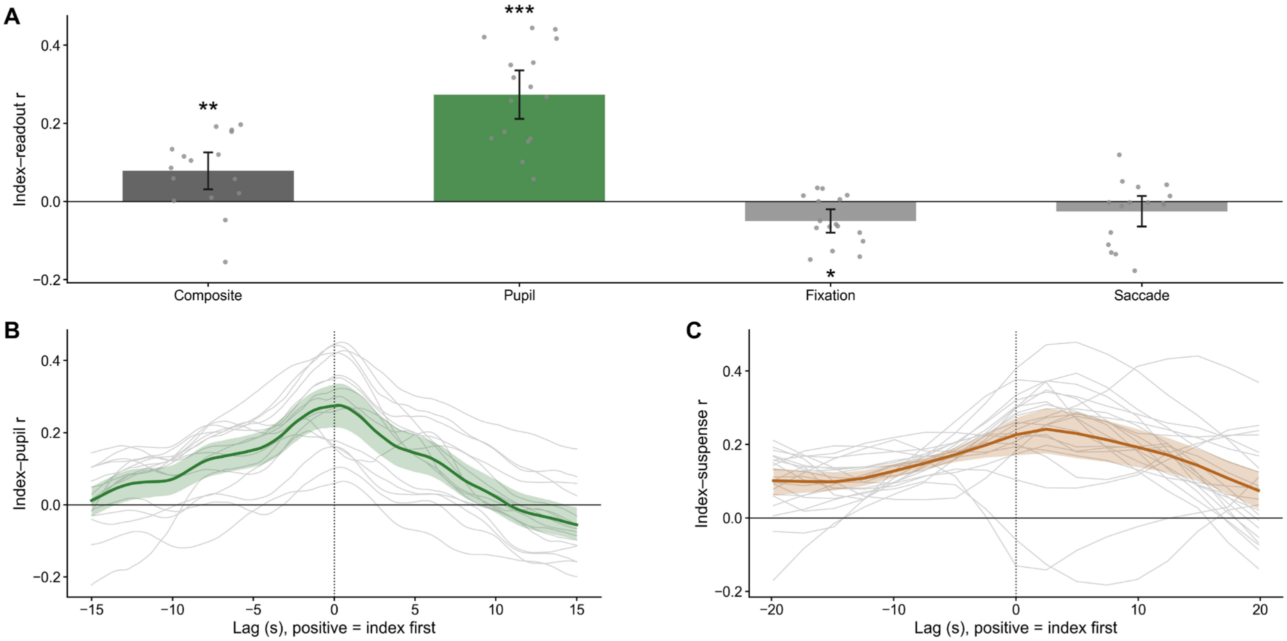


**Figure S4. Eye-tracking components and the timing of the readouts.** (A) Mean per-patient correlation between the anxiogenic index and each eye-tracking measure, with 95% confidence intervals; points are patients. Wilcoxon signed-rank test against zero: * $p < 0.05$, ** $p < 0.01$, *** $p < 0.001$. (B) Cross-correlation between anxiogenicity and each patient’s pupil diameter (gray), and their mean with bootstrap 95% confidence interval; positive lags mean anxiogenicity comes first. (C) The same for each rater’s suspense ratings, in rating bins of 2.48 s.

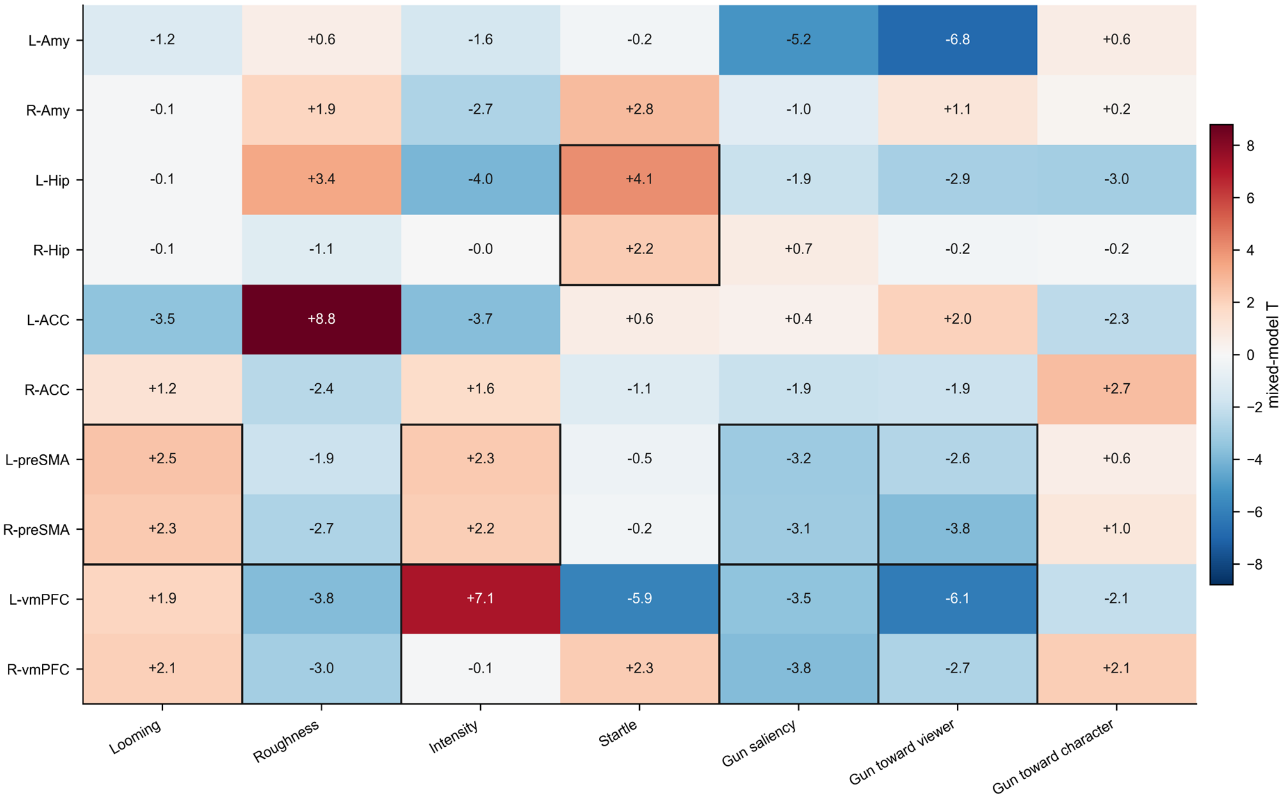



**Figure S5. Single-unit firing rate against each video feature, for every lateralized region.** Values are the mixed-model $T$ statistic of rate against each feature, which treats the autocorrelated 1 s bins as independent and is shown for direction only; boxed squares mark the feature-by-structure pairs with the same sign and $|T| > 2$ in both hemispheres (8 of 35). Mutual information, tested against a circular-shift null that keeps the autocorrelation, does not detect a dependence of rate on any feature in any region (0 of 70 region-by-feature combinations after FDR correction), so the individual features do not reveal a rate code that anxiogenicity misses.

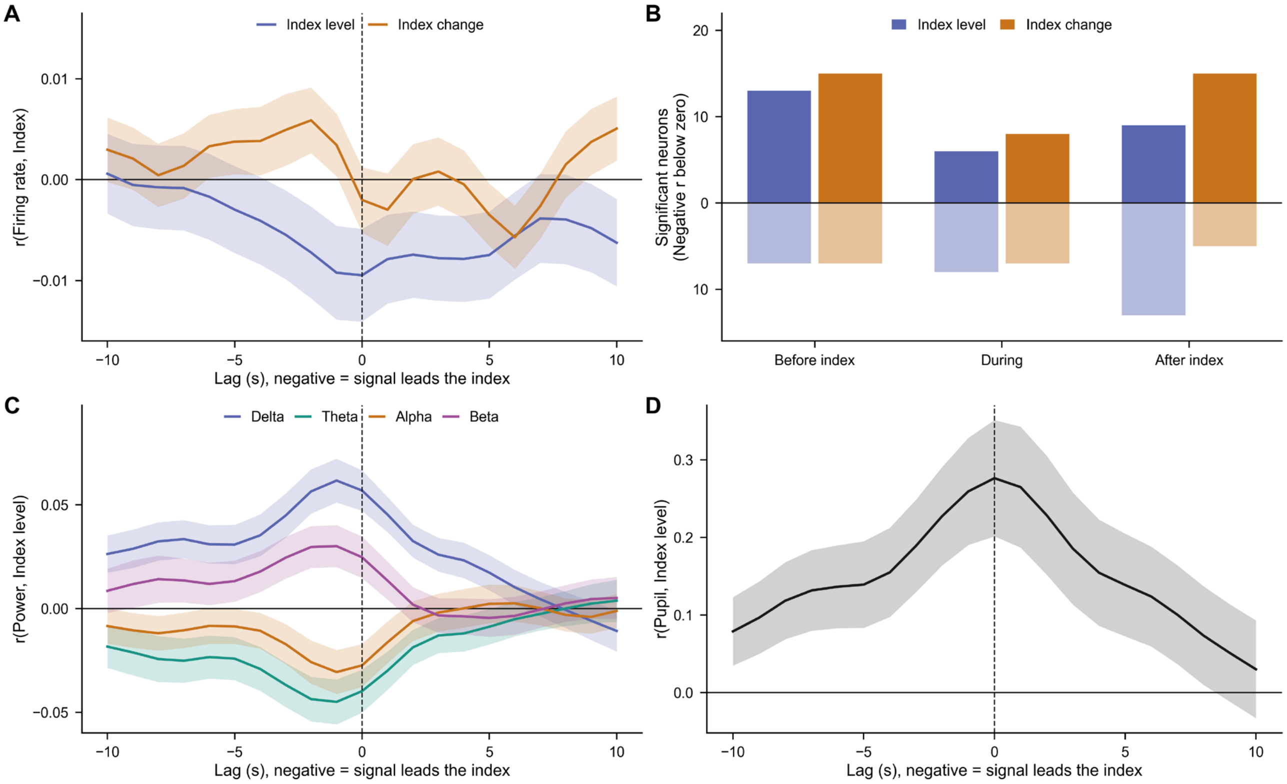


**Figure S6. Lagged relation with the anxiogenic index, first viewing.** Negative lags mean the neural or pupil signal leads anxiogenicity. (A) Mean correlation of firing rate with the anxiogenicity level and with its rate of change (833 neurons). (B) Neurons significant at any lag ($p$ corrected across lags), by peak lag: before (−2 s or earlier), during (−1 to 1 s) and after (2 s or later); bars above zero are positive correlations and bars below zero negative. (C) 1/f-normalized band power and the anxiogenicity level (150 contacts). (D) Cleaned pupil and the anxiogenicity level (16 patients), the positive control. Shading is the 95% confidence interval.

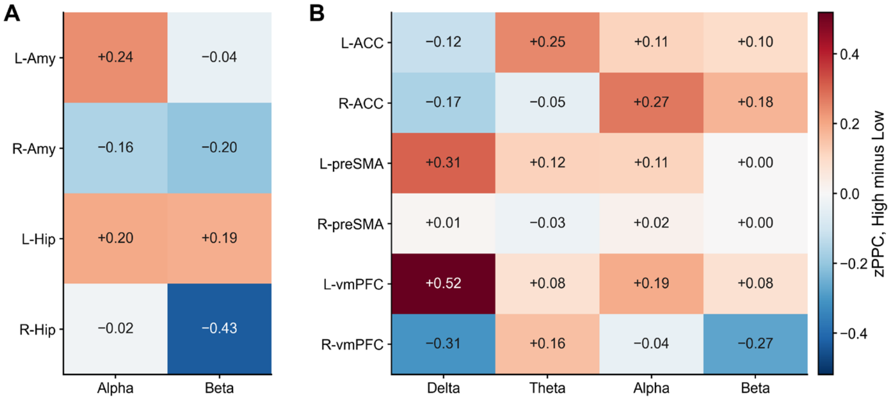


**Figure S7. High-minus-low anxiogenicity spike-field coupling outside the 8 hypothesized combinations.** (A) Alpha and beta in the amygdala and hippocampus; delta and theta are shown in Figure 3. (B) All four bands in the ACC, preSMA and vmPFC. Split into thirds, first viewing. Values are the difference in zPPC. None of the 32 combinations was significant (uncorrected sign-flip permutation test, all $p \geq 0.14$).

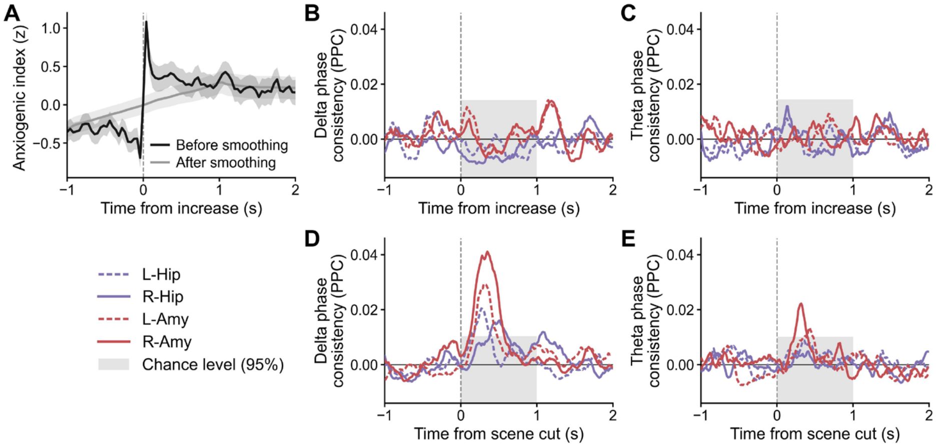


**Figure S8. Delta and theta phase around increases in anxiogenicity and around scene cuts, first viewing.** (A) The anxiogenic index around its 60 steepest increases, before and after the 2 s smoothing; lines are means and shading is the SEM. (B, C) Phase consistency across the 60 increases in delta (B) and theta (C): the PPC across events, averaged over the in-region macro contacts (L-Hip and L-Amy, $n = 15$; R-Hip and R-Amy, $n = 16$). (D, E) The same across the 84 scene cuts, as a positive control. The gray area marks the second tested after each event, up to the level that the highest consistency exceeds for only 5% of shifted event times. After increases in anxiogenicity, no region exceeded it in either band (all $q \geq 0.54$); the later rise of delta in the amygdala, at 1.2 s, was not significant either ($q = 0.22$). The 30 steepest increases and increases of the smoothed index gave no significant result on either viewing (smallest $q = 0.071$). After scene cuts, delta exceeded it in all four regions (all $q < 0.001$), and theta in L-Amy ($q = 0.018$) and R-Amy ($q < 0.001$).

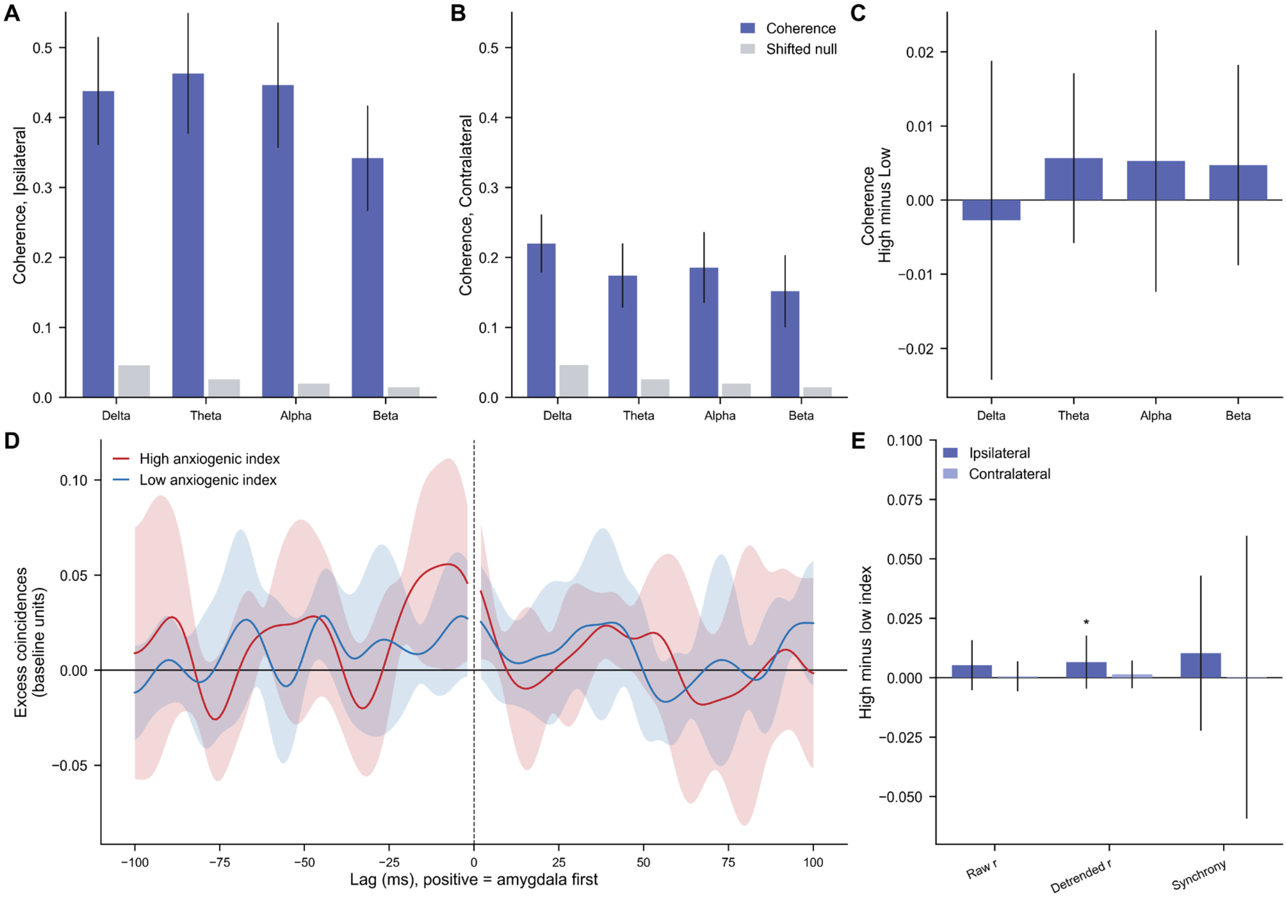


**Figure S9. Amygdala-hippocampus interaction, first viewing.** (A, B) Coherence over the video between the amygdala and hippocampal macro contacts, ipsilateral (31 pairs, 16 patients) and contralateral (30 pairs,

15 patients); gray is the shifted-signal null. (C) Coherence in high minus low anxiogenicity epochs, ipsilateral pairs. Intervals in A–C are computed over pairs; stars give the uncorrected group circular-shift test, and no difference survived FDR correction. (D) Cross-correlogram of ipsilateral amygdala and hippocampal neuron pairs, excess over the 100 ms jitter expectation in baseline units, high and low anxiogenicity; mean and 95% confidence interval over the 7 patients with at least 10 pairs. (E) High minus low anxiogenicity for the neuron pairs: coactivation $r$ in 50 ms bins, the same with each 1 s mean removed, and synchrony within 25 ms (1023 ipsilateral and 1135 contralateral pairs, 11 patients each); intervals over patient means, stars from the uncorrected patient-level circular-shift test. * $p < 0.05$.

### Supplementary tables

| Component | Mean $r$ across patients | Wilcoxon $p$ | Patients positive |
| --- | --- | --- | --- |
| Composite ** | +0.079 | 0.005 | 14 of 16 |
| Pupil *** | +0.274 | $3.1 \times 10^{-5}$ | 16 of 16 |
| Fixation * | −0.050 | 0.013 | 6 of 16 |
| Saccade | −0.025 | 0.298 | 5 of 16 |

**Table S1.** The physiological validation decomposed by component. The composite effect is carried by pupil diameter alone; fixation duration changes in the opposite direction and saccade rate shows no effect, so averaging the three dilutes the effect. Asterisks mark the Wilcoxon signed-rank test against zero across patients: * $p < 0.05$, ** $p < 0.01$, *** $p < 0.001$.

| Readout | First $r$ | First + | First $p$ | Second $r$ | Second + | Second $p$ | Decrease | Paired $p$ |
| --- | --- | --- | --- | --- | --- | --- | --- | --- |
| Composite (mean of the three) ** | +0.094 | 12/13 | 0.002 | +0.007 | 8/13 | 0.542 | +0.087 | 0.006 |
| Pupil diameter *** | +0.285 | 13/13 | $2.4 \times 10^{-4}$ | +0.176 | 12/13 | $4.9 \times 10^{-4}$ | +0.109 | 0.040 |
| Fixation duration | −0.034 | 6/13 | 0.094 | −0.062 | 4/13 | 0.040 | +0.029 | 0.542 |
| Saccade rate | −0.034 | 3/13 | 0.146 | −0.052 | 2/13 | 0.010 | +0.019 | 0.376 |

**Table S2.** Anxiogenicity-physiology coupling on the first versus the second viewing, for the composite readout and for each of its three components, in the 13 patients who have both sessions. The first viewing is restricted to those same 13, so the contrast is within subjects. “First $p$” and “Second $p$” are one-sample Wilcoxon signed-rank tests of that arm against zero; “Paired $p$” is the Wilcoxon signed-rank test on each patient’s own first-minus-second difference. Asterisks mark the first-viewing test against zero: ** $p < 0.01$, *** $p < 0.001$.

| Band | With 1/f normalization | Without 1/f normalization |
| --- | --- | --- |
| Delta | +0.056 ($4.1 \times 10^{-9}$) | +0.015 (0.094) |
| Theta | −0.038 ($4.2 \times 10^{-4}$) | −0.045 ($5.2 \times 10^{-4}$) |
| Alpha | −0.026 (0.017) | −0.047 ($1.3 \times 10^{-4}$) |
| Beta | +0.022 (0.019) | −0.059 ($6.7 \times 10^{-10}$) |

**Table S3.** Band power against the anxiogenic index, pooled over the 150 macro contacts of the 16 patients, as grand-mean $r$ with the mixed-model $p$ ($z(r) \sim 1 + (1 \mid \text{patient})$). Without 1/f normalization, band power is the mean log power over the band’s frequencies.

| Region | Band | Contacts | Mean $r$ | 95% CI | $p$ | FDR $p$ |
| --- | --- | --- | --- | --- | --- | --- |
| L-Amy | delta | 15 | +0.034 | +0.001 to +0.063 | 0.041 | 0.077 |
| L-Amy | theta | 15 | −0.015 | −0.045 to +0.019 | 0.422 | 0.489 |
| L-Amy | alpha | 15 | −0.024 | −0.055 to +0.009 | 0.163 | 0.233 |

| Region | Band | Contacts | Mean $r$ | 95% CI | $p$ | FDR $p$ |
|---|---|---|---|---|---|---|
| L-Amy | beta | 15 | +0.007 | −0.027 to +0.036 | 0.785 | 0.849 |
| R-Amy * | delta | 16 | +0.039 | +0.009 to +0.069 | 0.010 | 0.023 |
| R-Amy | theta | 16 | −0.012 | −0.043 to +0.019 | 0.461 | 0.513 |
| R-Amy | alpha | 16 | −0.028 | −0.059 to +0.003 | 0.081 | 0.136 |
| R-Amy | beta | 16 | −0.001 | −0.031 to +0.030 | 0.960 | 0.960 |
| L-Hip *** | delta | 15 | +0.066 | +0.034 to +0.095 | $3.2 \times 10^{-5}$ | $2.1 \times 10^{-4}$ |
| L-Hip ** | theta | 15 | −0.056 | −0.085 to −0.022 | $1.0 \times 10^{-3}$ | 0.004 |
| L-Hip * | alpha | 15 | −0.047 | −0.078 to −0.014 | 0.005 | 0.014 |
| L-Hip ** | beta | 15 | +0.052 | +0.019 to +0.082 | 0.002 | 0.007 |
| R-Hip *** | delta | 16 | +0.061 | +0.032 to +0.091 | $5.0 \times 10^{-5}$ | $2.9 \times 10^{-4}$ |
| R-Hip * | theta | 16 | −0.044 | −0.075 to −0.013 | 0.006 | 0.014 |
| R-Hip | alpha | 16 | −0.014 | −0.045 to +0.018 | 0.399 | 0.483 |
| R-Hip | beta | 16 | +0.015 | −0.015 to +0.046 | 0.323 | 0.417 |
| L-ACC *** | delta | 14 | +0.073 | +0.038 to +0.100 | $1.7 \times 10^{-5}$ | $1.6 \times 10^{-4}$ |
| L-ACC *** | theta | 14 | −0.076 | −0.103 to −0.038 | $2.0 \times 10^{-5}$ | $1.6 \times 10^{-4}$ |
| L-ACC | alpha | 14 | −0.002 | −0.035 to +0.031 | 0.894 | 0.917 |
| L-ACC * | beta | 14 | +0.049 | +0.014 to +0.078 | 0.005 | 0.014 |
| R-ACC *** | delta | 16 | +0.066 | +0.037 to +0.096 | $1.2 \times 10^{-5}$ | $1.6 \times 10^{-4}$ |
| R-ACC * | theta | 16 | −0.044 | −0.075 to −0.013 | 0.006 | 0.014 |
| R-ACC | alpha | 16 | −0.032 | −0.064 to −0.001 | 0.045 | 0.082 |
| R-ACC | beta | 16 | +0.023 | −0.007 to +0.054 | 0.132 | 0.203 |
| L-preSMA *** | delta | 15 | +0.070 | +0.038 to +0.099 | $1.1 \times 10^{-5}$ | $1.6 \times 10^{-4}$ |
| L-preSMA ** | theta | 15 | −0.051 | −0.081 to −0.017 | 0.003 | 0.010 |
| L-preSMA | alpha | 15 | −0.016 | −0.047 to +0.017 | 0.353 | 0.441 |

| **Region** | **Band** | **Contacts** | **Mean $r$** | **95% CI** | **$p$** | **FDR $p$** |
|---|---|---|---|---|---|---|
| L-preSMA | beta | 15 | +0.025 | −0.009 to +0.054 | 0.160 | 0.233 |
| R-preSMA *** | delta | 16 | +0.065 | +0.035 to +0.095 | $1.9 \times 10^{-5}$ | $1.6 \times 10^{-4}$ |
| R-preSMA ** | theta | 16 | −0.054 | −0.085 to −0.023 | $6.9 \times 10^{-4}$ | 0.003 |
| R-preSMA | alpha | 16 | −0.024 | −0.056 to +0.007 | 0.132 | 0.203 |
| R-preSMA * | beta | 16 | +0.038 | +0.007 to +0.068 | 0.015 | 0.031 |
| L-vmPFC * | delta | 13 | +0.046 | +0.009 to +0.074 | 0.012 | 0.025 |
| L-vmPFC | theta | 13 | −0.022 | −0.047 to +0.020 | 0.428 | 0.489 |
| L-vmPFC | alpha | 13 | −0.039 | −0.068 to −0.0001 | 0.049 | 0.085 |
| L-vmPFC | beta | 13 | +0.013 | −0.030 to +0.036 | 0.853 | 0.898 |
| R-vmPFC * | delta | 14 | +0.047 | +0.013 to +0.076 | 0.005 | 0.014 |
| R-vmPFC | theta | 14 | −0.025 | −0.053 to +0.012 | 0.218 | 0.297 |
| R-vmPFC * | alpha | 14 | −0.050 | −0.080 to −0.014 | 0.005 | 0.014 |
| R-vmPFC | beta | 14 | +0.027 | −0.012 to +0.052 | 0.223 | 0.297 |

**Table S4.** Band power against the anxiogenic index for every lateralized region and band (one mixed model per band, $z(r) \sim 0 + C(\text{region}) + (1 \mid \text{patient})$). Mean $r$ is the mean over contacts, and the 95% CI and $p$ come from the mixed model. 20 of 40 survive FDR correction. Mutual information between band power and anxiogenicity did not exceed its circular-shift null in any of the 40 combinations (Table S13). Asterisks mark the FDR-corrected $p$: * $p < 0.05$, ** $p < 0.01$, *** $p < 0.001$.

| **Region and band** | **Grouping** | **Neurons** | **High - low** | **Permutation $p$** |
|---|---|---|---|---|
| Hippocampus delta | both hemispheres | 137 | +0.413 | 0.077 |
| Hippocampus delta * | L-Hip | 58 | +0.425 | 0.028 |
| Hippocampus delta | R-Hip | 79 | +0.405 | 0.292 |
| Hippocampus theta * | both hemispheres | 137 | +0.337 | 0.033 |
| Hippocampus theta | L-Hip | 58 | +0.015 | 0.919 |
| Hippocampus theta * | R-Hip | 79 | +0.573 | 0.012 |
| Amygdala delta | both hemispheres | 207 | −0.144 | 0.413 |
| Amygdala delta | L-Amy | 99 | +0.376 | 0.166 |
| Amygdala delta ** | R-Amy | 108 | −0.620 | 0.004 |
| Amygdala theta | both hemispheres | 207 | −0.014 | 0.917 |
| Amygdala theta | L-Amy | 99 | −0.086 | 0.617 |
| Amygdala theta | R-Amy | 108 | +0.052 | 0.832 |

**Table S5.** Spike-field coupling with the hemispheres pooled or kept separate (high minus low anxiogenicity, split into thirds, first viewing). In the amygdala, the delta differences have opposite signs in the two hemispheres (L-Amy +0.38, R-Amy −0.62) and cancel when pooled. Hippocampal theta is significant in R-Hip and remains significant when the hemispheres are pooled, with a smaller difference. Hippocampal delta has similar differences in L-Hip and R-Hip but is significant only in L-Hip, and is non-significant when pooled. * $p < 0.05$, ** $p < 0.01$, uncorrected sign-flip permutation test across neurons.

| Readout | Predictor | MI index (bits) | MI predictor (bits) | Difference | 95% CI | Index greater | Predictor rank |
|---|---|---|---|---|---|---|---|
| Pupil * | Looming | 0.0703 | 0.0143 | +0.0560 | +0.0366 to +0.0774 | 16/16 | 8 |
| Pupil | Roughness | 0.0703 | 0.0512 | +0.0191 | −0.0003 to +0.0371 | 12/16 | 4 |
| Pupil * | Intensity | 0.0703 | 0.0345 | +0.0358 | +0.0155 to +0.0568 | 13/16 | 6 |
| Pupil * | Startle | 0.0703 | 0.0032 | +0.0671 | +0.0458 to +0.0906 | 16/16 | 9 |
| Pupil * | Gun saliency | 0.0703 | 0.0154 | +0.0549 | +0.0338 to +0.0765 | 14/16 | 7 |
| Pupil | Gun toward viewer | 0.0703 | 0.0655 | +0.0048 | −0.0091 to +0.0189 | 8/16 | 2 |
| Pupil * | Gun toward character | 0.0703 | 0.0454 | +0.0249 | +0.0042 to +0.0448 | 12/16 | 5 |
| Pupil * | Auditory channel | 0.0703 | 0.0009 | +0.0694 | +0.0478 to +0.0931 | 16/16 | 10 |
| Pupil * | Visual channel | 0.0703 | 0.0519 | +0.0184 | +0.0095 to +0.0277 | 13/16 | 3 |
| Suspense * | Looming | 0.0483 | 0.0135 | +0.0349 | +0.0220 to +0.0480 | 19/22 | 9 |
| Suspense | Roughness | 0.0483 | 0.0454 | +0.0030 | −0.0169 to +0.0213 | 13/22 | 3 |
| Suspense | Intensity | 0.0483 | 0.0697 | −0.0214 | −0.0667 to +0.0182 | 12/22 | 1 |
| Suspense | Startle | 0.0483 | 0.0398 | +0.0085 | −0.0282 to +0.0382 | 17/22 | 4 |
| Suspense * | Gun saliency | 0.0483 | 0.0105 | +0.0378 | +0.0267 to +0.0501 | 20/22 | 10 |
| Suspense * | Gun toward viewer | 0.0483 | 0.0199 | +0.0284 | +0.0163 to +0.0409 | 18/22 | 8 |
| Suspense * | Gun toward character | 0.0483 | 0.0206 | +0.0277 | +0.0133 to +0.0430 | 17/22 | 6 |
| Suspense * | Auditory channel | 0.0483 | 0.0202 | +0.0282 | +0.0078 to +0.0489 | 16/22 | 7 |
| Suspense * | Visual channel | 0.0483 | 0.0393 | +0.0091 | +0.0006 to +0.0178 | 13/22 | 5 |

**Table S6.** Information about each readout carried by the anxiogenic index and by each of its features and channels (Gaussian-copula mutual information, bits; pupil diameter at 25 Hz in 16 patients, suspense on 193 rating bins in 22 raters). Difference is the participant mean of the anxiogenic index minus the predictor, with its 95% bootstrap confidence interval (2000 participant resamples); index greater is the number of participants in whom the anxiogenic index carried more information; predictor rank is the rank of the predictor among the 10 (index, seven features, two channels) by mean information, where the anxiogenic index ranks first for pupil diameter and second for suspense. Asterisks mark an interval above zero.

| Readout | Null | Participants | MI above null mean | Mean zMI | Group Wilcoxon $p$ | Individually significant |
| --- | --- | --- | --- | --- | --- | --- |
| Pupil *** | circular shift | 16 | 16/16 | +1.87 | $1.5 \times 10^{-5}$ | 6/16 |
| Suspense * | circular shift | 22 | 15/22 | +0.34 | 0.043 | 1/22 |

**Table S7.** Mutual information between the anxiogenic index and each independent readout, $z$-scored against the circular-shift null (zMI), which preserves each series’ autocorrelation. The group test is a one-sided Wilcoxon signed-rank test on the per-participant zMI. * $p < 0.05$, *** $p < 0.001$.

| Patient | MI (nats) | Null mean (circular) | zMI | $p$ (circular) |
| --- | --- | --- | --- | --- |
| sub-CS49 ** | 0.210 | 0.035 | +4.81 | 0.002 |
| sub-CS47 ** | 0.174 | 0.032 | +4.00 | 0.002 |
| sub-CS55 ** | 0.187 | 0.052 | +3.12 | 0.002 |
| sub-CS54 ** | 0.171 | 0.044 | +2.96 | 0.008 |
| sub-CS56 ** | 0.165 | 0.050 | +2.78 | 0.004 |
| sub-CS41 * | 0.112 | 0.035 | +1.93 | 0.048 |
| sub-CS58 | 0.071 | 0.019 | +1.75 | 0.058 |
| sub-CS53 | 0.266 | 0.109 | +1.72 | 0.058 |
| sub-CS43 | 0.133 | 0.067 | +1.64 | 0.068 |
| sub-CS60 | 0.114 | 0.048 | +1.59 | 0.088 |
| sub-CS62 | 0.100 | 0.055 | +0.98 | 0.172 |
| sub-CS57 | 0.067 | 0.033 | +0.88 | 0.190 |
| sub-CS51 | 0.054 | 0.030 | +0.64 | 0.202 |
| sub-CS48 | 0.060 | 0.037 | +0.60 | 0.257 |
| sub-CS44 | 0.045 | 0.028 | +0.46 | 0.230 |
| sub-CS42 | 0.043 | 0.039 | +0.08 | 0.409 |

**Table S8.** Per-patient mutual information between the anxiogenic index and pupil diameter, $z$-scored against the circular-shift null (zMI), with its $p$-value. * $p < 0.05$, ** $p < 0.01$.

| Rater | MI (nats) | Null mean (circular) | zMI | $p$ (circular) |
| --- | --- | --- | --- | --- |
| rater22 * | 0.233 | 0.134 | +1.84 | 0.040 |
| rater17 | 0.256 | 0.169 | +1.47 | 0.070 |
| rater15 | 0.211 | 0.128 | +1.45 | 0.086 |
| rater07 | 0.149 | 0.085 | +1.44 | 0.076 |
| rater19 | 0.233 | 0.152 | +1.32 | 0.080 |
| rater10 | 0.172 | 0.116 | +1.09 | 0.148 |
| rater16 | 0.279 | 0.219 | +0.94 | 0.200 |
| rater14 | 0.206 | 0.146 | +0.88 | 0.156 |
| rater09 | 0.272 | 0.229 | +0.71 | 0.265 |

| **Rater** | **MI (nats)** | **Null mean (circular)** | **zMI** | ***p* (circular)** |
| --- | --- | --- | --- | --- |
| rater03 | 0.101 | 0.080 | +0.51 | 0.301 |
| rater11 | 0.085 | 0.066 | +0.41 | 0.331 |
| rater04 | 0.134 | 0.127 | +0.14 | 0.437 |
| rater18 | 0.073 | 0.067 | +0.13 | 0.461 |
| rater21 | 0.207 | 0.204 | +0.06 | 0.421 |
| rater13 | 0.175 | 0.172 | +0.05 | 0.499 |
| rater01 | 0.177 | 0.183 | −0.11 | 0.545 |
| rater12 | 0.087 | 0.103 | −0.34 | 0.601 |
| rater06 | 0.103 | 0.126 | −0.46 | 0.661 |
| rater08 | 0.085 | 0.105 | −0.48 | 0.685 |
| rater05 | 0.127 | 0.180 | −0.88 | 0.806 |
| rater20 | 0.003 | 0.039 | −0.93 | 0.743 |
| rater02 | 0.074 | 0.159 | −1.68 | 0.960 |

**Table S9.** Per-rater mutual information between the anxiogenic index and the suspense ratings, $z$-scored against the circular-shift null (zMI), with its $p$-value. * $p < 0.05$.

| **Region** | **Patients** | **Patients negative** | **Mean per-neuron *r*** | **Wilcoxon *p*** | **Mixed-model *T*** |
| --- | --- | --- | --- | --- | --- |
| L-Amy | 10 | 8/10 | −0.0172 | 0.064 | −3.98 |
| R-Amy | 11 | 6/11 | −0.0094 | 0.520 | +0.22 |
| L-Hip | 5 | 3/5 | −0.0153 | 0.312 | −3.77 |
| R-Hip | 8 | 4/8 | +0.0006 | 0.945 | −1.39 |
| L-ACC | 7 | 4/7 | +0.0218 | 0.688 | +0.72 |
| R-ACC | 8 | 5/8 | −0.0058 | 0.461 | −0.78 |
| L-preSMA | 9 | 7/9 | −0.0222 | 0.055 | −2.01 |
| R-preSMA * | 9 | 7/9 | −0.0239 | 0.020 | −3.55 |
| L-vmPFC | 4 | 3/4 | −0.0476 | 0.250 | −3.72 |
| R-vmPFC | 6 | 4/6 | −0.0057 | 0.844 | −1.46 |

**Table S10.** Single-unit firing rate against the anxiogenic index. For each lateralized region: the patients with at least three neurons in the region, the number whose mean per-neuron correlation is negative, the mean of those patient means, and the Wilcoxon signed-rank test across patients, uncorrected (R-preSMA $q = 0.20$ after FDR correction across the 10 regions). The mixed-model $T$ is from $z$(rate) ~ anxiogenicity with nested patient and neuron intercepts; it treats the autocorrelated bins as independent and is reported for direction only, and because it gives each neuron, not each patient, equal weight, its sign can differ from the patient mean. * $p < 0.05$.

| **Region** | **Band** | **Neurons** | **High** | **Low** | **High - low** | **Permutation *p*** |
| --- | --- | --- | --- | --- | --- | --- |
| L-Amy | delta | 99 | +1.342 | +0.966 | +0.376 | 0.166 |
| L-Amy | theta | 99 | +0.627 | +0.713 | −0.086 | 0.617 |
| L-Amy | alpha | 98 | +0.343 | +0.103 | +0.240 | 0.195 |
| L-Amy | beta | 99 | +0.087 | +0.126 | −0.040 | 0.762 |

| Region | Band | Neurons | High | Low | High - low | Permutation *p* |
|---|---|---|---|---|---|---|
| R-Amy ** | delta | 108 | +0.933 | +1.552 | −0.620 | 0.004 |
| R-Amy | theta | 108 | +0.670 | +0.618 | +0.052 | 0.832 |
| R-Amy | alpha | 104 | +0.627 | +0.786 | −0.159 | 0.532 |
| R-Amy | beta | 108 | +0.165 | +0.369 | −0.204 | 0.189 |
| L-Hip * | delta | 58 | +0.396 | −0.029 | +0.425 | 0.028 |
| L-Hip | theta | 58 | −0.096 | −0.111 | +0.015 | 0.919 |
| L-Hip | alpha | 58 | +0.132 | −0.065 | +0.197 | 0.203 |
| L-Hip | beta | 58 | +0.123 | −0.065 | +0.189 | 0.316 |
| R-Hip | delta | 79 | +1.268 | +0.863 | +0.405 | 0.292 |
| R-Hip * | theta | 79 | +0.941 | +0.368 | +0.573 | 0.012 |
| R-Hip | alpha | 79 | +1.027 | +1.046 | −0.019 | 0.951 |
| R-Hip | beta | 79 | +0.312 | +0.744 | −0.432 | 0.141 |
| L-ACC | delta | 54 | +0.088 | +0.208 | −0.120 | 0.491 |
| L-ACC | theta | 54 | +0.314 | +0.065 | +0.248 | 0.338 |
| L-ACC | alpha | 54 | +0.140 | +0.026 | +0.114 | 0.575 |
| L-ACC | beta | 54 | +0.042 | −0.053 | +0.095 | 0.640 |
| R-ACC | delta | 67 | +0.064 | +0.230 | −0.166 | 0.404 |
| R-ACC | theta | 67 | +0.094 | +0.142 | −0.047 | 0.801 |
| R-ACC | alpha | 67 | +0.114 | −0.159 | +0.273 | 0.151 |
| R-ACC | beta | 67 | −0.019 | −0.197 | +0.178 | 0.315 |
| L-preSMA | delta | 89 | +0.451 | +0.144 | +0.307 | 0.149 |
| L-preSMA | theta | 89 | +0.405 | +0.285 | +0.120 | 0.548 |
| L-preSMA | alpha | 87 | +0.164 | +0.049 | +0.115 | 0.474 |
| L-preSMA | beta | 89 | −0.008 | −0.011 | +0.004 | 0.978 |
| R-preSMA | delta | 77 | +0.313 | +0.303 | +0.009 | 0.961 |
| R-preSMA | theta | 77 | +0.058 | +0.086 | −0.028 | 0.842 |
| R-preSMA | alpha | 76 | −0.143 | −0.165 | +0.022 | 0.872 |
| R-preSMA | beta | 77 | +0.182 | +0.181 | +0.001 | 0.998 |
| L-vmPFC | delta | 33 | +1.111 | +0.593 | +0.518 | 0.215 |
| L-vmPFC | theta | 33 | +0.590 | +0.511 | +0.079 | 0.860 |
| L-vmPFC | alpha | 33 | +0.461 | +0.269 | +0.191 | 0.506 |
| L-vmPFC | beta | 33 | +0.062 | −0.016 | +0.078 | 0.801 |
| R-vmPFC | delta | 52 | +0.541 | +0.847 | −0.306 | 0.550 |
| R-vmPFC | theta | 52 | +0.089 | −0.067 | +0.156 | 0.438 |
| R-vmPFC | alpha | 52 | −0.039 | +0.001 | −0.040 | 0.820 |
| R-vmPFC | beta | 52 | −0.052 | +0.221 | −0.273 | 0.250 |

**Table S11.** Spike-field coupling, high versus low anxiogenicity, for every lateralized region and band (split into thirds, first viewing). *p*-values are uncorrected; * $p < 0.05$, ** $p < 0.01$, sign-flip permutation test across neurons.

| Region and band | Condition | Neurons | Mean phase (°) | Resultant $R$ | Rayleigh $p$ |
| --- | --- | --- | --- | --- | --- |
| R-Hip theta | High anxiogenicity | 13 locked | −101 | 0.59 | 0.009 |
| R-Hip theta | Low anxiogenicity | 8 locked | −101 | 0.51 | 0.127 |
| R-Hip theta | Within-neuron shift, high minus low | 6 | +5 | 0.91 | 0.002 |
| L-Hip delta | High anxiogenicity | 58, all | −84 | 0.26 | 0.018 |
| L-Hip delta | Low anxiogenicity | 58, all | | 0.04 | 0.91 |
| R-Amy delta | High anxiogenicity | 17 locked | −144 | 0.49 | 0.014 |
| R-Amy delta | Low anxiogenicity | 26 locked | −147 | 0.41 | 0.011 |
| R-Amy delta | Within-neuron shift, high minus low | 11 | −3 | 0.87 | $1.1 \times 10^{-5}$ |

**Table S12.** Preferred phase of the three coupling effects. Rayleigh test on the individually locked neurons, or on all neurons for L-Hip delta, where too few are individually locked; the within-neuron shift is the circular mean of each locked neuron’s high-minus-low change in preferred phase. 0° is the field peak, −90° the rising edge. The mean phase of L-Hip delta in low anxiogenicity is not given because the phases are not concentrated ($R = 0.04$).

| Measure | First viewing, 16 patients | First viewing, 13 patients | Second viewing, 13 patients | Second minus first (between-viewing test) |
| --- | --- | --- | --- | --- |
| *Anxiogenic index validation* | | | | |
| Pupil diameter: mean $r$ with anxiogenicity across patients | 0.274 ($p < 0.001$) | 0.285 ($p < 0.001$) | 0.176 ($p < 0.001$) | −0.109 ($p = 0.040$) |
| Physiological composite: mean $r$ with anxiogenicity across patients | 0.079 ($p = 0.005$) | 0.094 ($p = 0.002$) | 0.007 ($p = 0.542$) | −0.087 ($p = 0.006$) |
| Fixation duration: mean $r$ with anxiogenicity across patients | −0.050 ($p = 0.013$) | −0.034 ($p = 0.094$) | −0.062 ($p = 0.040$) | −0.029 ($p = 0.542$) |
| Saccade rate: mean $r$ with anxiogenicity across patients | −0.025 ($p = 0.298$) | −0.034 ($p = 0.146$) | −0.052 ($p = 0.010$) | −0.019 ($p = 0.376$) |
| *Firing rate* | | | | |
| Neurons with rate correlated to anxiogenicity (binomial $p$ against 5%) | 9.2% ($p < 0.001$) | 9.6% ($p < 0.001$) | 5.8% ($p = 0.193$) | −3.7% ($p = 0.012$) |
| Amygdala: mixed-model slope of $z$(rate) on anxiogenicity | −0.007 ($p = 0.010$) | −0.006 ($p = 0.057$) | −0.0005 ($p = 0.869$) | 0.005 ($p = 0.390$); patient means $p = 0.305$, 13 patients |
| Hippocampus: mixed-model slope of $z$(rate) on anxiogenicity | −0.013 ($p < 0.001$) | −0.014 ($p < 0.001$) | −0.008 ($p = 0.082$) | 0.003 ($p = 0.716$); patient means $p = 0.652$, 9 patients |
| ACC: mixed-model slope of $z$(rate) on anxiogenicity | −0.0004 ($p = 0.918$) | 0.004 ($p = 0.429$) | 0.019 ($p < 0.001$) | 0.019 ($p = 0.048$); patient means $p = 0.426$, 9 patients |
| preSMA: mixed-model slope of $z$(rate) on anxiogenicity | −0.013 ($p < 0.001$) | −0.011 ($p = 0.005$) | −0.011 ($p = 0.011$) | 0.001 ($p = 0.876$); patient means $p = 0.700$, 11 patients |
| vmPFC: mixed-model slope of $z$(rate) on anxiogenicity | −0.017 ($p < 0.001$) | −0.016 ($p = 0.002$) | 0.003 ($p = 0.518$) | 0.020 ($p = 0.049$); patient means $p = 0.765$, 11 patients |

| Measure | First viewing, 16 patients | First viewing, 13 patients | Second viewing, 13 patients | Second minus first (between-viewing test) |
| --- | --- | --- | --- | --- |
| *Band power* | | | | |
| Delta: pooled $r$ of 1/f-normalized power with anxiogenicity | 0.056 ($p < 0.001$) | 0.062 ($p < 0.001$) | 0.047 ($p < 0.001$) | −0.015 ($p = 0.204$) |
| Theta: pooled $r$ of 1/f-normalized power with anxiogenicity | −0.038 ($p < 0.001$) | −0.049 ($p < 0.001$) | −0.032 ($p < 0.001$) | 0.017 ($p = 0.193$) |
| Alpha: pooled $r$ of 1/f-normalized power with anxiogenicity | −0.026 ($p = 0.017$) | −0.022 ($p = 0.093$) | −0.016 ($p = 0.104$) | 0.006 ($p = 0.606$) |
| Beta: pooled $r$ of 1/f-normalized power with anxiogenicity | 0.022 ($p = 0.019$) | 0.030 ($p = 0.003$) | 0.015 ($p = 0.177$) | −0.015 ($p = 0.120$) |
| Region-by-band combinations with FDR $q < 0.05$ (of 40) | 20 | 18 | 10 | 0 changed at $q < 0.05$ |
| *Spike-field coupling* | | | | |
| R-Hip theta: zPPC high minus low anxiogenicity | 0.573 ($p = 0.012$) | 0.673 ($p = 0.030$) | −0.442 ($p = 0.034$) | −0.887 ($p = 0.012$); patient means $p = 0.688$, 6 patients |
| L-Hip delta: zPPC high minus low anxiogenicity | 0.425 ($p = 0.028$) | 0.535 ($p = 0.026$) | 0.224 ($p = 0.616$) | −0.316 ($p = 0.748$); patient means $p = 0.625$, 5 patients |
| R-Amy delta: zPPC high minus low anxiogenicity | −0.620 ($p = 0.004$) | −0.536 ($p = 0.011$) | 0.368 ($p = 0.226$) | 0.892 ($p = 0.021$); patient means $p = 0.131$, 10 patients |
| Amygdala and hippocampus region-by-band combinations with permutation $p < 0.05$ (of 16) | 3 | 4 | 2 | 0 changed at $q < 0.05$ |
| *Preferred phase* | | | | |
| R-Hip theta: high-minus-low shift in preferred phase, all neurons, mean, ° (Rayleigh $p$) | −28 ($p = 0.851$) | −48 ($p = 0.146$) | 44 ($p = 0.382$) | |
| R-Hip theta: locked neurons in high anxiogenicity, resultant $R$ (Rayleigh $p$) | 0.588 ($p = 0.009$) | 0.654 ($p = 0.006$) | 0.755 ($p = 0.049$) | |
| L-Hip delta: high-minus-low shift in preferred phase, all neurons, mean, ° (Rayleigh $p$) | −22 ($p = 0.087$) | −18 ($p = 0.026$) | −24 ($p = 0.827$) | |
| L-Hip delta: locked neurons in high anxiogenicity, resultant $R$ (Rayleigh $p$) | 0.377 ($p = 0.444$) | 0.377 ($p = 0.444$) | 0.720 ($p = 0.227$) | |
| R-Amy delta: high-minus-low shift in preferred phase, all neurons, mean, ° (Rayleigh $p$) | 0 ($p = 0.009$) | −13 ($p = 0.024$) | 26 ($p < 0.001$) | |
| R-Amy delta: locked neurons in high anxiogenicity, resultant $R$ (Rayleigh $p$) | 0.492 ($p = 0.014$) | 0.472 ($p = 0.026$) | 0.257 ($p = 0.147$) | |
| *Local and remote fields* | | | | |

| Measure | First viewing, 16 patients | First viewing, 13 patients | Second viewing, 13 patients | Second minus first (between-viewing test) |
| --- | --- | --- | --- | --- |
| R-Hip theta: local minus remote change in zPPC | 0.526 ($p = 0.035$) | 0.516 ($p = 0.135$) | −0.297 ($p = 0.215$) | −0.633 ($p = 0.120$); patient means $p = 0.438$, 6 patients |
| L-Hip delta: local minus remote change in zPPC | 0.277 ($p = 0.194$) | 0.420 ($p = 0.086$) | −0.306 ($p = 0.336$) | −0.709 ($p = 0.084$); patient means $p = 0.438$, 5 patients |
| R-Amy delta: local minus remote change in zPPC | −0.818 ($p < 0.001$) | −0.815 ($p = 0.001$) | 0.184 ($p = 0.595$) | 1.010 ($p = 0.015$); patient means $p = 0.065$, 10 patients |
| *Lagged correlation* | | | | |
| Firing rate and anxiogenicity level: neurons significant at any lag (binomial $p$ against 5%) | 6.7% ($p = 0.017$) | 7.3% ($p = 0.005$) | 6.6% ($p = 0.042$) | −0.7% ($p = 0.663$) |
| Firing rate and anxiogenicity change: neurons significant at any lag (binomial $p$ against 5%) | 6.8% ($p = 0.012$) | 7.2% ($p = 0.009$) | 6.6% ($p = 0.042$) | −0.5% ($p = 0.742$) |
| Delta power: regions with $q < 0.05$ at any lag / median peak lag (s) | 7 / −1 | 6 / −1 | 3 / 0 | −0.013 ($p = 0.033$) |
| Theta power: regions with $q < 0.05$ at any lag / median peak lag (s) | 3 / −1 | 4 / −1 | 2 / 0 | −0.015 ($p = 0.003$) |
| Alpha power: regions with $q < 0.05$ at any lag / median peak lag (s) | 1 / −1 | 1 / −1 | 0 / 0 | −0.001 ($p = 0.972$) |
| Beta power: regions with $q < 0.05$ at any lag / median peak lag (s) | 5 / −1 | 5 / −0.5 | 1 / −1 | −0.007 ($p = 0.090$) |
| Pupil diameter, the positive control: median peak lag (s) / patients significant | 0 / 7 | 0 / 6 | 1 / 1 | |
| *Mutual information with anxiogenicity* | | | | |
| Pupil diameter: mean zMI (Wilcoxon $p$ against 0) | 1.871 ($p < 0.001$) | 2.011 ($p < 0.001$) | 0.852 ($p = 0.040$) | −1.159 ($p = 0.021$) |
| Pupil diameter: patients with circular-shift $p < 0.05$ (binomial $p$ against 5%) | 6 ($p < 0.001$) | 6 ($p < 0.001$) | 2 ($p = 0.135$) | |
| Physiological composite: mean zMI (Wilcoxon $p$ against 0) | 0.668 ($p = 0.014$) | 0.617 ($p = 0.024$) | 0.277 ($p = 0.446$) | −0.340 ($p = 0.191$) |
| Physiological composite: patients with circular-shift $p < 0.05$ (binomial $p$ against 5%) | 2 ($p = 0.189$) | 1 ($p = 0.487$) | 2 ($p = 0.135$) | |
| *Firing rate, mutual information with anxiogenicity and each feature* | | | | |
| Anxiogenic index: neurons with circular-shift $p < 0.05$ (binomial $p$ against 5%) | 5.0% ($p = 0.500$) | 5.4% ($p = 0.346$) | 6.3% ($p = 0.082$) | 0.9% ($p = 0.478$) |
| Looming: neurons with circular-shift $p < 0.05$ (binomial $p$ against 5%) | 6.2% ($p = 0.062$) | 5.8% ($p = 0.181$) | 5.2% ($p = 0.441$) | −0.7% ($p = 0.627$) |

| Measure | First viewing, 16 patients | First viewing, 13 patients | Second viewing, 13 patients | Second minus first (between-viewing test) |
| --- | --- | --- | --- | --- |
| Roughness: neurons with circular-shift $p < 0.05$ (binomial $p$ against 5%) | 5.4% ($p = 0.318$) | 5.1% ($p = 0.482$) | 5.3% ($p = 0.371$) | 0.3% ($p = 0.900$) |
| Intensity: neurons with circular-shift $p < 0.05$ (binomial $p$ against 5%) | 6.4% ($p = 0.046$) | 6.1% ($p = 0.106$) | 6.8% ($p = 0.029$) | 0.7% ($p = 0.651$) |
| Startle: neurons with circular-shift $p < 0.05$ (binomial $p$ against 5%) | 5.5% ($p = 0.265$) | 6.0% ($p = 0.140$) | 4.5% ($p = 0.726$) | −1.4% ($p = 0.263$) |
| Gun saliency: neurons with circular-shift $p < 0.05$ (binomial $p$ against 5%) | 5.4% ($p = 0.318$) | 5.1% ($p = 0.482$) | 6.0% ($p = 0.149$) | 0.9% ($p = 0.542$) |
| Gun toward viewer: neurons with circular-shift $p < 0.05$ (binomial $p$ against 5%) | 5.9% ($p = 0.139$) | 6.0% ($p = 0.140$) | 5.3% ($p = 0.371$) | −0.6% ($p = 0.632$) |
| Gun toward character: neurons with circular-shift $p < 0.05$ (binomial $p$ against 5%) | 4.9% ($p = 0.563$) | 4.9% ($p = 0.553$) | 5.5% ($p = 0.305$) | 0.6% ($p = 0.707$) |
| Regions with neuron-level $q < 0.05$ for anxiogenicity (of 10) | 0 | 0 | 0 | |
| Region-by-feature combinations with neuron-level $q < 0.05$ (of 70) | 0 | 0 | 0 | |
| *Band power, mutual information with anxiogenicity* | | | | |
| Delta: contacts with circular-shift $p < 0.05$ (binomial $p$ against 5%) | 3.3% ($p = 0.874$) | 4.1% ($p = 0.735$) | 9.8% ($p = 0.019$) | 0.196 ($p = 0.118$) |
| Theta: contacts with circular-shift $p < 0.05$ (binomial $p$ against 5%) | 2.0% ($p = 0.982$) | 2.5% ($p = 0.947$) | 9.0% ($p = 0.043$) | 0.089 ($p = 0.498$) |
| Alpha: contacts with circular-shift $p < 0.05$ (binomial $p$ against 5%) | 4.0% ($p = 0.766$) | 3.3% ($p = 0.864$) | 4.9% ($p = 0.575$) | −0.055 ($p = 0.685$) |
| Beta: contacts with circular-shift $p < 0.05$ (binomial $p$ against 5%) | 4.0% ($p = 0.766$) | 4.1% ($p = 0.735$) | 3.3% ($p = 0.864$) | 0.191 ($p = 0.096$) |
| Region-by-band combinations with contact-level $q < 0.05$ (of 40) | 0 | 0 | 0 | |
| *Coupling with thirds defined by physiology* | | | | |
| R-Hip theta, thirds defined by pupil diameter: zPPC high minus low | −0.116 ($p = 0.563$) | −0.179 ($p = 0.378$) | −0.068 ($p = 0.766$) | 0.129 ($p = 0.685$); patient means $p = 0.844$, 6 patients |
| L-Hip delta, thirds defined by pupil diameter: zPPC high minus low | 0.084 ($p = 0.740$) | 0.222 ($p = 0.448$) | −0.515 ($p = 0.109$) | −0.716 ($p = 0.113$); patient means $p = 0.812$, 5 patients |
| R-Amy delta, thirds defined by pupil diameter: zPPC high minus low | −0.050 ($p = 0.863$) | −0.311 ($p = 0.256$) | 0.631 ($p = 0.035$) | 0.844 ($p = 0.030$); patient means $p = 0.625$, 10 patients |

**Table S13.** First and second viewing compared for every analysis. The between-viewing test uses the 13 patients with both viewings; entries give the estimate and its $p$ value. The same contacts or patients in both viewings are tested as paired data. Neurons, which are sorted separately per viewing except in sub-CS41, 43 and 62, are tested with a mixed model with a patient random intercept; for these rows the last column also gives a Wilcoxon signed-rank test on paired patient means. Suspense is absent because no second-viewing ratings exist. Fractions of significant neurons are compared with Fisher’s exact test, and the phase rows use different neuron sets from Table S12. For band-power mutual information and for the lagged correlation of band power, the last column is the paired change per contact, in zMI and in $|z(r)|$ at the peak lag. Empty entries have no between-viewing estimate. LFP rows use the signals with the repeated stretches deleted (Materials and Methods 2.1). First-viewing coupling values of the 16 patients, and the main coupling values of the 13 patients, are those of Tables 2 and 3.
